# Weber’s law implies performance-limiting slow noise in evidence accumulation

**DOI:** 10.64898/2026.12.01.770616

**Authors:** Victoria Shavina, Sandro Ackermann, Alexandre Pouget, Valerio Mante

## Abstract

Weber’s law states that the perceived change in a physical stimulus is determined by a relative measure, namely the magnitude of the true change divided by the magnitude of the stimulus. Weber’s law is observed in domains as varied as time, weight, numerosity, length, brightness, and statistical inference, but its mechanistic origins remain a matter of debate. Here we introduce a novel perceptual decision-making task in humans to show that Weber’s law applies also to the temporal accumulation of evidence. Fits of a large family of stochastic models show that Weber’s law in our task reflects the existence of performance-limiting, slow internal noise that varies over trials but is constant over seconds or longer. Because of slow noise, accumulation of new evidence may not lead to improved performance, even though participants do not implement a decision boundary. Our findings suggest that behavioral variability and Weber’s law are primarily due to slow or correlated neural noise, as it could arise from suboptimal inference, computation noise, or fluctuations in internal states. Widely observed deviations from perfect accumulation of evidence in decision-making tasks, which were previously interpreted as resulting from a decision boundary, may thus reflect an unrecognized manifestation of Weber’s law.

## Introduction

Weber’s law captures a prominent regularity in how humans and animals perceive physical quantities as varied as weight, numerosity, and time (*1*–*28*). Across all these domains, a given fixed difference in the magnitude of two exemplars is easy to perceive when the average magnitude of the exemplars is small but becomes progressively harder to perceive when the average magnitude is increased. Weber’s law holds when the smallest, still perceivable difference between exemplars is exactly proportional to their average magnitude. It has long been recognized that Weber’s law can be interpreted as a statement about the variability in the percept elicited across different presentations of a given fixed stimulus (*13, 29*–*32*). For Weber’s law to hold, the standard deviation of a percept must be proportional to the mean of the percept elicited by that stimulus. The exact mechanisms leading to this relation are still a matter of debate, even almost two centuries after Weber’s law was first formulated.

Given the fundamental relation between Weber’s law and the variability of perceptual judgments, it appears plausible that the mechanisms leading to Weber’s law may be linked to the processes of evidence accumulation that are thought to underly many types of decisions (*33*–*35*). Indeed, one main goal of models of evidence accumulation is to explain the properties of variability in decisions and how this variability is reflected in the accuracy, confidence, or reaction times of choices (*33*–*36*). Yet, connections in the literature between Weber’s law and processes of evidence accumulation remain sparse (*16, 37*–*43*), when considering the importance of such models in many fields of study spanning from psychology to neuroscience, and the finding that Weber’s law applies to a wide range of perceptual and behavioral phenomena across these fields (*1*–*28, 44*–*51*).

Notably, some of the few studies that have directly examined the potential link between Weber’s law and evidence accumulation have reached what appear to be mutually exclusive conclusions about the nature of this link. Recent work on perceptual discrimination has suggested that Weber’s law reflects the operation of an accumulation process that is bounded by a decision threshold and limited by noise that is temporally uncorrelated (*52*). This conclusion stands completely at odds with one of the earliest mechanistic explanations of Weber’s law (*16*), which instead relies on an accumulation process that is not bounded and limited by noise that is highly correlated across the individual pieces of evidence contributing to a given perceptual judgment.

Such contradictory conclusions arguably reflect broader challenges with how models of evidence accumulation are applied and interpreted to reveal decision processes. The exact formulation of such models varies widely across the extensive literature on decision-making, in all key aspects of the involved mechanisms. First, the evidence to be accumulated can reflect a true, physical quantity of a stimulus (*34, 41, 53*–*62*), or alternatively can be implemented as a relative measure (*13, 26, 36, 42, 43, 63*–*76*), as it would result for example from a process of divisive normalization (*77*). Second, both the evidence and the accumulation process can be corrupted by one or more noise sources with different properties (*78*), including temporally uncorrelated noise such as in drift-diffusion models (*33*–*35, 55, 56, 79*–*87*), variability of a stimulus-dependent drift-rate such as in extended drift-diffusion (*34, 35*) and accumulator models (*55, 88*–*98*), or trial-by-trial variability in other parameters of the accumulation process (*26, 35, 99*–*101*). Third, the accumulation process may be terminated when it reaches a fixed or time-dependent decision-boundary (*36, 67, 68, 85, 88, 102*–*109*), leading to the subsequent evidence to be discarded, or continues unbounded until the end of the stimulus presentation (*56, 58, 110*–*112*). Many different combinations of these mechanisms have been successfully used to explain similar behavioral observations across different experiments and model systems. This finding suggests that distinguishing between the corresponding, distinct hypotheses about the processes underlying decisions may often be more challenging than appreciated.

To address this challenge, and to clarify the relation between evidence accumulation and Weber’s law, we leveraged a novel motion-discrimination paradigm to systematically evaluate a large family of models that together incorporate the main mechanisms of evidence accumulation proposed in the past literature (*33, 56*). In our paradigm, the strength of motion evidence, and the resulting task-difficulty, can be modified without adding any noise to the stimuli themselves, a critical difference to classic tasks based on random-dot stimuli (*64, 67, 113*–*116*). Our experimental design provided several novel, unambiguous insights into the mechanisms of decision-making. Most importantly, we found that when fast, uncorrelated noise is not added directly to the stimulus, discrimination performance is primarily limited by internal noise that is slow, i.e. strongly correlated across time. In this regime, an increase in stimulus duration leads to only small or no improvements in performance, even though evidence accumulation is not terminated by a decision-boundary. The observed saturation of performance at long stimulus durations rather amounts to a previously largely unrecognized, but potentially pervasive, manifestation of Weber’s law in decision-making.

## Results

We studied the mechanisms underlying variability in perceptual decisions with a novel behavioral paradigm combining into one the key features of several past decision-making tasks (*56, 114, 116*). Human participants (N = 15, 214214 total trials) were instructed to report the prevalent direction of motion in a visual stimulus consisting of random sequences of motion pulses interleaved with static periods (Fig. 1a,b). The sequences varied in duration from 3 to 15 “slots”, whereby each slot lasted 129 ms and contained either a static image (30% probability) or a pulse of rightward or leftward motion (each 35% probability). We constructed individual pulses by filtering spatio-temporal noise with two planar filters in frequency space (Fig. S1). The filters were designed to elicit optimal responses in two populations of neurons in visual area MT with opposing direction preference, whereby the relative weight of the two filters set the motion strength of individual pulses (*117, 118*). Motion strength was kept fixed within a sequence but varied across sequences. Task difficulty was determined by the difference in the number of pulses in the two directions and the motion strength of individual pulses, representing two independent “axes of difficulty” in the paradigm (Fig. 1b). By incorporating these two axes into a single paradigm, we combine features of paradigms based on pulsative evidence (*56, 58, 72, 110, 119, 120*) and on steady stimuli of varying intensity (*71, 73*–*75, 114, 116, 121*).

**Figure 1:**
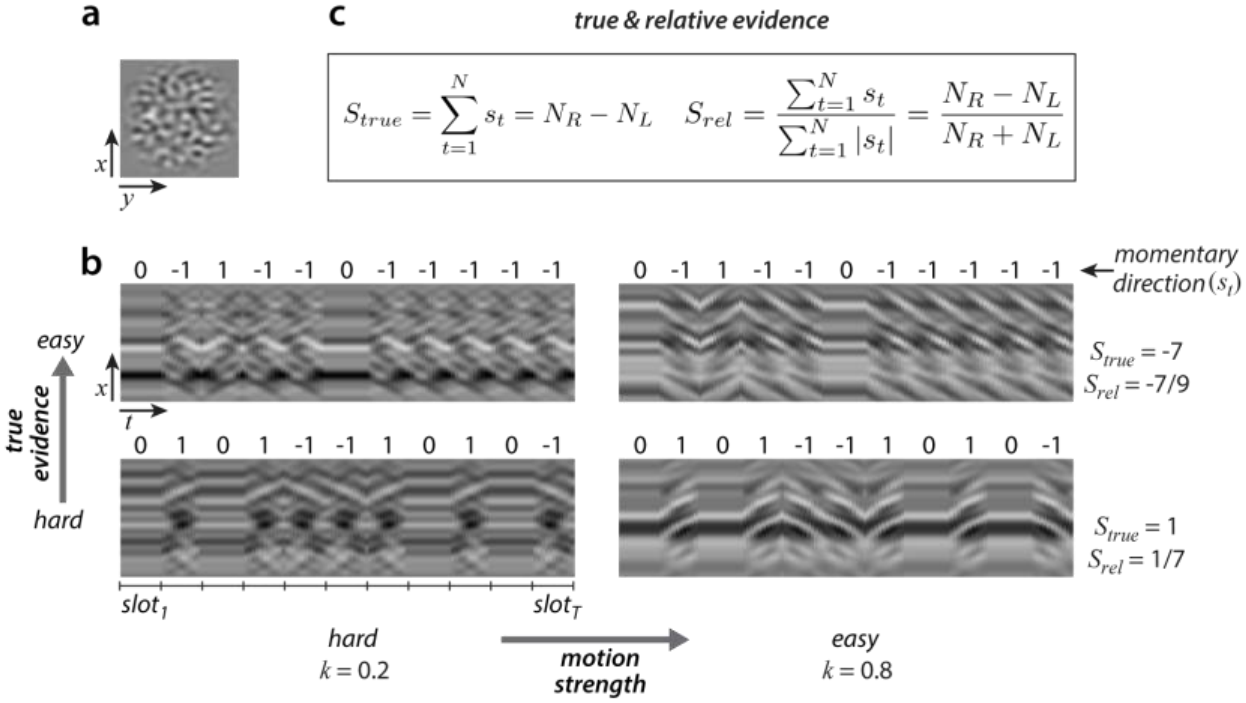
Sequence composition and pulse strength determine task difficulty. **a**, Spatial snapshot of a visual stimulus at a single time during a sequence, showing how luminance (gray-scale) varied over space at that time. **b**, Space-time slices through four example sequences, showing how luminance varied over the horizontal location (*x*) and time (*t*) at a single vertical location (*y*). A sequence consisted of *N* = 3-15 slots (“duration”) each containing either a pulse of motion to the right (momentary direction s_t_ > 0), to the left (s_t_ < 0), or a static image (s_t_ = 0). The first slot was always static. Participants were instructed to report the prevalent direction of motion in a sequence (the sign of true evidence, *S*_*true*_). Task difficulty was controlled along two independent “axes”: the true evidence, i.e. the relative number of pulses to the right and left (vertical axis); and the motion strength of individual pulses, which was fixed within a sequence, but varied across sequences (horizontal axis). **c**, Definition of true and relative evidence for each sequence, based on the total number of pulses to the right (*N*_*R*_) and to the left (*N*_*L*_).

True evidence for a given pulse sequence can be defined as the difference between the number of pulses in the two directions (Fig. 1c). For most sequence durations, performance increases with true evidence, consistent with an underlying accumulation process (Fig. 2a; left). However, true evidence alone cannot account for the participants’ decisions. A model assuming that choices are determined by weighted true evidence, i.e. the product of motion strength and true evidence, cannot capture the dependency of performance on task variables (Fig. 2d, lines). In particular, this model fails to capture the observation that, for a given level of true evidence, performance declines for longer stimuli (Fig. 2a; middle). One possible explanation of this decline, which we evaluate in detail below, is that the accumulation of true evidence is not perfect, for example due to effects of a decision-boundary (*36, 67, 68, 85, 103, 109*), or because of leaks or instability in the accumulation (*55, 122*–*129*).

**Figure 2:**
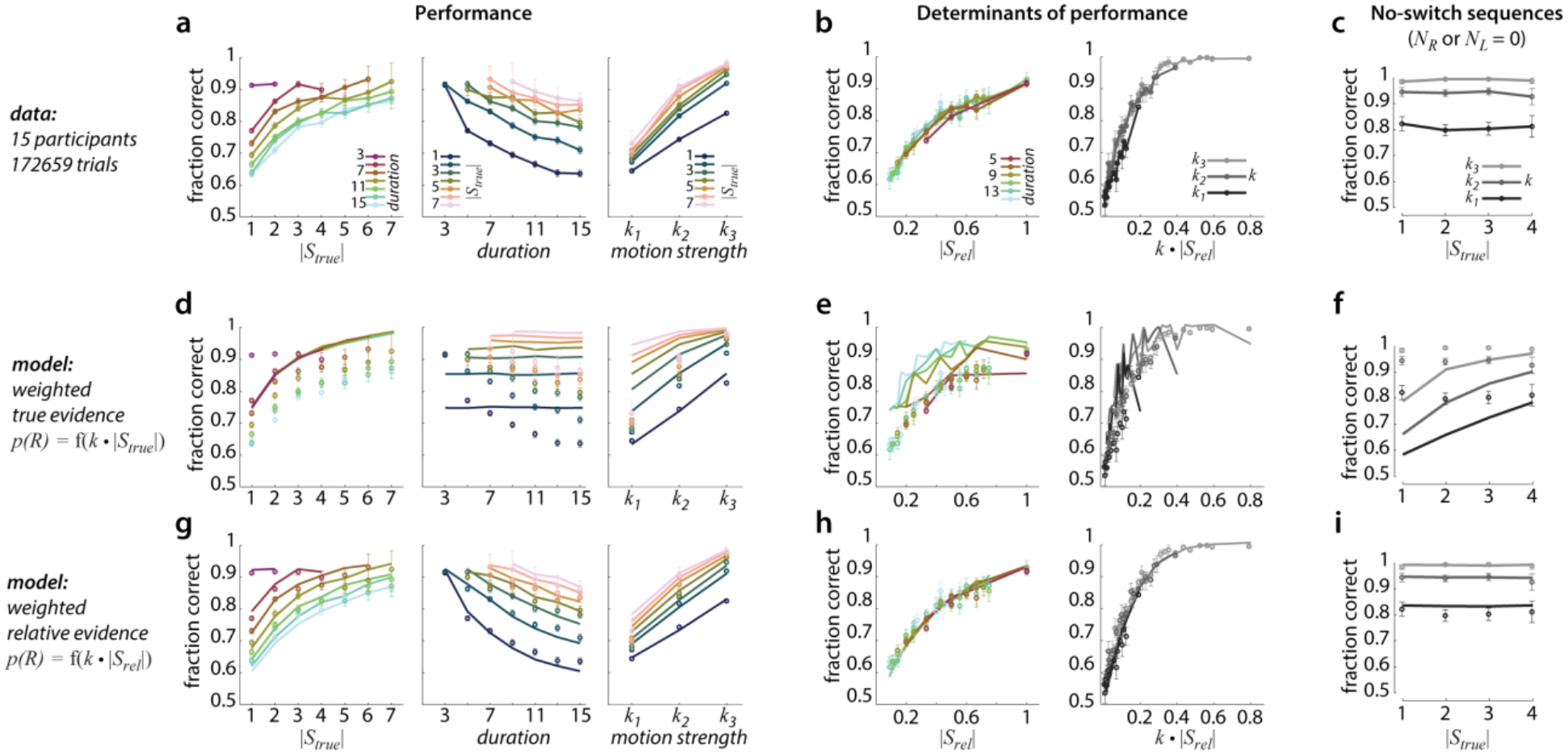
Accumulation of evidence follows Weber’s law. **a-c**, Measured behavior (points and curves). **d-i**, Measured behavior (points) and model predictions (curves). **a**, Average performance (fraction correct; average over participants) for different combinations of task parameters (axes and colors). The magnitude of true evidence (left) and motion strength (right) strongly influence performance, but do not fully determine it— performance also strongly depends on duration (middle). Error bars represent 95% confidence intervals. **b**, Performance is determined by relative evidence. Left: performance as a function of the magnitude of relative evidence (|*S*_*rel*_|) is largely invariant to duration (unlike when expressed as a function of true evidence; compare to **a**, left). Right: *weighted* relative evidence accounts for the effects of both motion strength (Fig. 1b, horizonal axis) and sequence composition (Fig. 1b, vertical axis) on performance. Error bars represent 95% confidence intervals. **c**, Performance for no-switch trials, for which all moving pulses have the same direction (only duration 5 sequences shown). Performance does not improve for repeated presentations of pulses in the same direction (increasing |*S*_*true*_|), even when motion strength is weak and performance not saturated (*k*_1_). Relative evidence is constant for no-switch trials (|*S*_*rel*_| = 1). Error bars represent 95% confidence intervals. **d-i**, Same as **a-c**, but for two models fit to the participants’ data (curves). The probability of rightward choice is given by a sigmoidal function (with 2 parameters: bias and slope) of weighted true evidence (**d-f**) or weighted relative evidence (**g-i**). The model based on weighted relative evidence accurately explains how performance depends on true evidence, duration, and motion strength (**g**), the dependency of performance on motion strength and sequence composition (**h**), and the failure to improve upon repeated presentation of pulses in the same direction (**i**).

### Accumulation of evidence follows Weber’s law

Unlike the true evidence, a measure of *relative* evidence can account for many aspects of the participants’ choices. We define relative evidence as the ratio of true evidence and the total number of pulses in a sequence, and weighted relative evidence as the product between this ratio and motion strength (Fig. 1c). A model assuming that choices are entirely determined by the weighted relative evidence accurately captures the combined effects of true evidence, duration, and motion strength on performance (Fig. 2g). The finding that performance reflects weighted relative evidence is equivalent to stating that behavior in our decision-making paradigm follows Weber’s law (*13, 30, 38*) (see also Appendix 1).

Several features of the data provided further support for the validity of Weber’s law. Performance curves based on relative evidence are largely overlapping for different durations, and approximately span a single, monotonically increasing function (Fig. 2b,h; left). This finding implies that duration per se has little influence on performance, beyond its indirect effect on the magnitude of relative evidence (see also Fig. S2). Likewise, performance curves based on weighted relative evidence are largely overlapping for different motion strengths, and again approximately span a single monotonically increasing function (Fig. 2b,h; right). This finding suggests that a single process determines how the two axes of difficulty in the paradigm affect performance (see also Appendix 2).

A further, somewhat counterintuitive manifestation of Weber’s law is apparent in what we term “no-switch” trials, for which all pulses in a sequence move in the same direction. Performance for no-switch trials is largely independent of true evidence, and instead only depends on motion strength (Fig. 2c: data; Fig. 2i: model; additional sequence durations in Fig. S3). This relation is a direct manifestation of Weber’s law, because relative evidence has a constant value of 1 for no-switch trials, irrespective of the number of presented pulses (Fig. 1c, for *N*_*R*_ = 0 or *N*_*L*_ = 0). For the highest motion strengths, the observed saturation of performance on no-switch trials could reflect a ceiling effect, whereby the first pulse in a sequence is already sufficient to achieve perfect performance. However, the same saturation also occurs at low motion strength, when performance is far from maximal (Fig. 2c, dark points; Fig. S2c: overall performance range 61% to 100%; Fig. S3). This finding rules out a ceiling effect and rather implies a striking inability to improve performance by accumulating the evidence provided by multiple pulses that all move in the same direction.

### Deviations from perfect accumulation of evidence

One implication of Weber’s law is that all pulses in a sequence contribute to the participants’ choices, as the computation of relative evidence requires the inclusion of all presented pulses (Fig. 1c). For this reason alone, it appears unlikely that the accumulation of evidence underlying choices in our paradigm is terminated by a decision-boundary, as is often assumed in the context of perceptual decision-making, even when (as here) the viewing duration of a stimulus is dictated by the experiment (*36, 67, 68, 85, 109*). Nonetheless, other mechanisms beyond a decision-bound could also lead to deviations from perfect accumulation and contribute to the observed saturation of performance on no-switch trials.

To identify potential deviations from perfect accumulation, we augmented the above models based on the accumulation of true and relative evidence (Fig. 2d-i) with one or more previously proposed mechanisms, including a decision-boundary, which terminates accumulation when the accumulated evidence reaches the boundary; an input gain, which weighs individual pulses based on when they are presented in a sequence; and a leak or instability term, which can implement forgetfulness or impulsiveness (Fig. 3, +bound, +gain, +leak). We allowed these mechanisms to be time dependent (2 parameters per mechanism, describing a constant or linear boundary, constant or linear leak, and linear or quadratic gain) to make the models flexible enough to implement, for example, a fixed or collapsing boundary (*106, 130*). We also tested a static history mechanism, which assumes that the weight of a given pulse on choice depends on whether the immediately preceding slot was static or a pulse in the same or opposite direction (Fig. 3, +history; 2 parameters in total).

**Figure 3:**
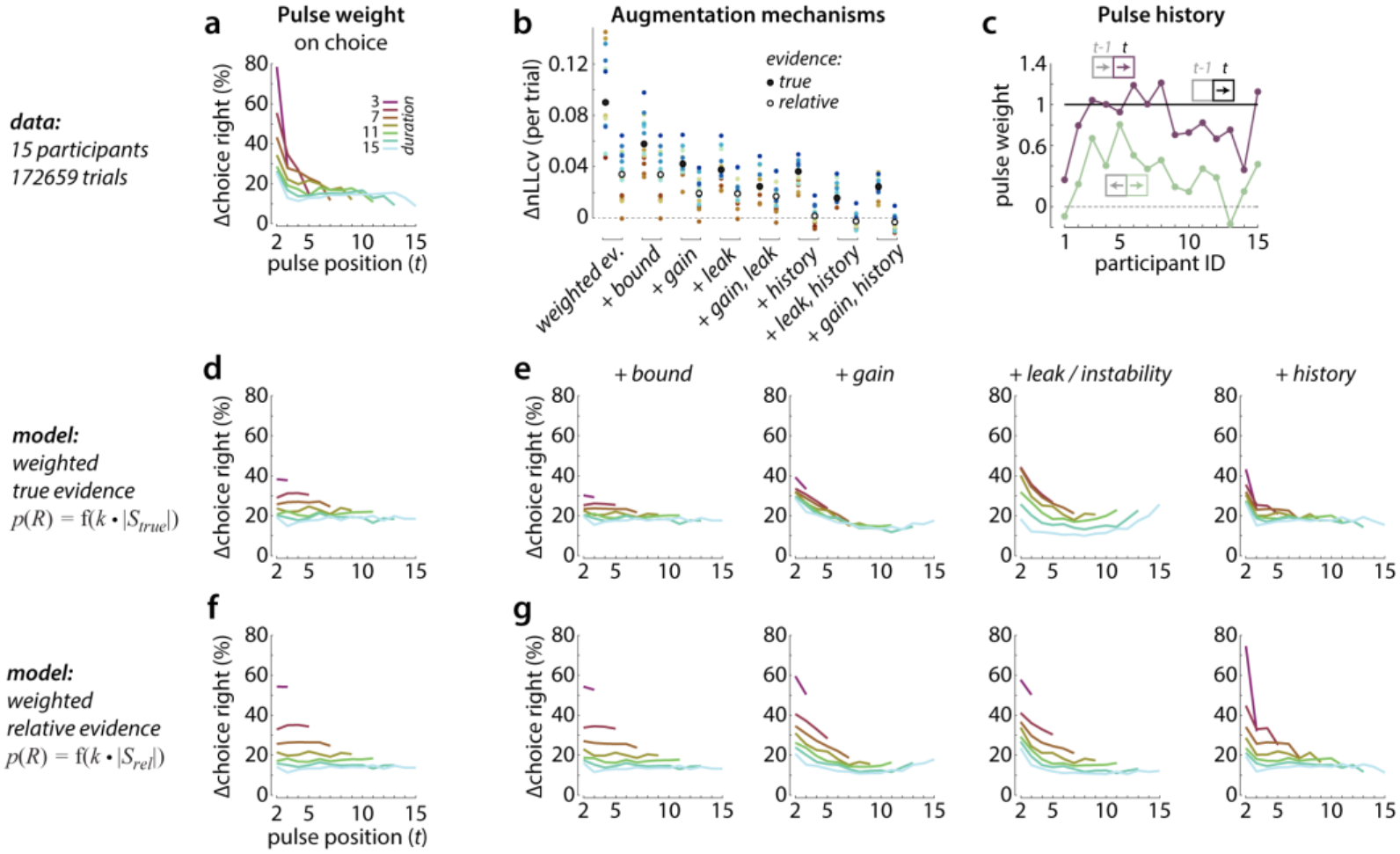
Deviations from perfect accumulation of evidence. **a**, Psychophysical kernels, averaged over participants. The kernels show the average influence of a pulse on choice (y-axis) as a function of the position of the pulse in the sequence (x-axis) and the duration of the sequence (color). **b**, Fit quality for models based on true and relative evidence, augmented with time-dependent mechanisms leading to deviations from perfect accumulation (cross-validated negative log-likelihood, relative to the best fast noise model in Fig. 4d per participant; colored points: participants; black and white circles: median over participants; better models have lower scores). Models based on relative evidence consistently fare better than models based on true evidence (white vs. black circles). The best performing model based on a single augmentation mechanism combines relative evidence with the history mechanism. **c**, Parameters of the history mechanism, for each participant. The inferred pulse weight depends on the preceding pulse (purple: same direction; green: opposite direction; black: static). Pulses whose direction is opposite to that of the immediately preceding pulse (green) affect the choice less than other pulses (purple and black). **d-g**, Same as (**a**), but for fits of models in (**b**) with perfect accumulation (**d**,**f**) or augmented with a single mechanism (**e**,**g**). Deviations from flat psychophysical kernels are best explained by a history mechanism operating on weighed relative evidence (**g**: right), rather than deviations from perfect accumulation (**e**,**g**: three left panels).

We first assessed the resulting models quantitatively based on the cross-validated log-likelihood of the data and found that the history mechanism outperforms any other mechanism in isolation (Fig. 3b). Combining the history mechanism with another augmentation mechanism leads to only small or no improvements of model performance (Fig. 3b). Critically, for any given choice of augmentation mechanisms, the model based on relative evidence outperforms the corresponding model based on true evidence (Fig. 3b, nearby black vs. white circles, median across participants) providing further support for the validity of Weber’s law.

We also compared how well each augmentation mechanism alone can qualitatively explain the psychophysical kernels measured in our participants (Fig. 3a). These kernels quantify how the position of a pulse in a sequence affects its weight on the final choice and are often used to assess deviations from perfect accumulation in decision-making (*131*–*134*). We find that pulses shown early in a sequence have a larger influence on choice than pulses shown late, but the effect is most pronounced for short (red-orange) compared to long sequences (green-blue). In comparison, perfect accumulation of true and relative evidence both result in flat kernels, irrespective of sequence length, as the underlying definitions of evidence are invariant to reordering of the pulses in a sequence (Fig. 3d,f). The best qualitative match with the measured kernels is achieved by a model of relative evidence augmented with the history mechanism (Fig. 3g; +history), whereas the other mechanisms consistently fail to fully capture the interaction of sequence length and pulse positions in the measured kernels. The addition of a boundary has little effect on the fitted kernels (Fig. 3e,g; +bound), as the estimated boundaries lie so far from the starting point of the accumulation that they are almost never reached.

These findings provide strong support for Weber’s law in our task, i.e. the dependency of performance on relative evidence. The psychophysical kernels suggest that this dependency does not result from imperfections in the accumulation of true evidence or through the action of a decision-boundary. Nonetheless, not all pulses have the same weight on choice—due to a history mechanism, pulses that are preceded by a static slot or a pulse in the same direction have a substantially stronger weight than those preceded by a pulse in the opposite direction (Fig. 3c).

### Slow noise can explain Weber’s law

We hypothesized that the dependency of performance on relative evidence indirectly reflects the timescales of the neural noise that limits participants’ performance (*16, 135*–*142*). Analytical derivations show that Weber’s law can emerge from models of accumulation based on true evidence, if the dominant source of neural variability is slow neural noise that varies from trial to trial, but not within a sequence (Methods).

Notably, the above models based on true and relative evidence are inadequate to test this hypothesis, as they lack explicit noise terms. We thus fitted participants’ choices with *stochastic* models of accumulation. Critically, these models were based solely on true evidence, but in addition could incorporate up to three types of neural noise, each with a distinct temporal structure: slow sensory noise, fast memory noise, and fast sensory noise (Fig. 4a; noise of type 1, 2 & 3 respectively). In the models, the momentary sensory evidence amounts to a noisy representation of the strength and direction of individual pulses (Fig. 4a, left), which are accumulated towards a decision variable whose sign at the end of the sequence determines the choice (Fig. 4a, right). Fast memory noise is drawn randomly for each time increment and is added to the accumulated evidence. Fast sensory noise is only drawn randomly during pulses (but not for static slots) and is added to the momentary evidence. Slow sensory noise is similar to fast sensory noise, but is drawn only once per trial, rather than for each pulse. All three types of noise have been previously considered in models of decision-making, often in combination with a decision-boundary, but have not been systematically evaluated in their ability to capture decisions (*34, 35, 55, 56, 58, 79*–*84, 89*– *98, 110, 143*–*146*). Here we compared all possible combinations of these noise types in models implementing perfect accumulation of true evidence, of which some were augmented with the history mechanism (based on the results above, Fig. 3) and a choice bias (Fig. 4b).

**Figure 4:**
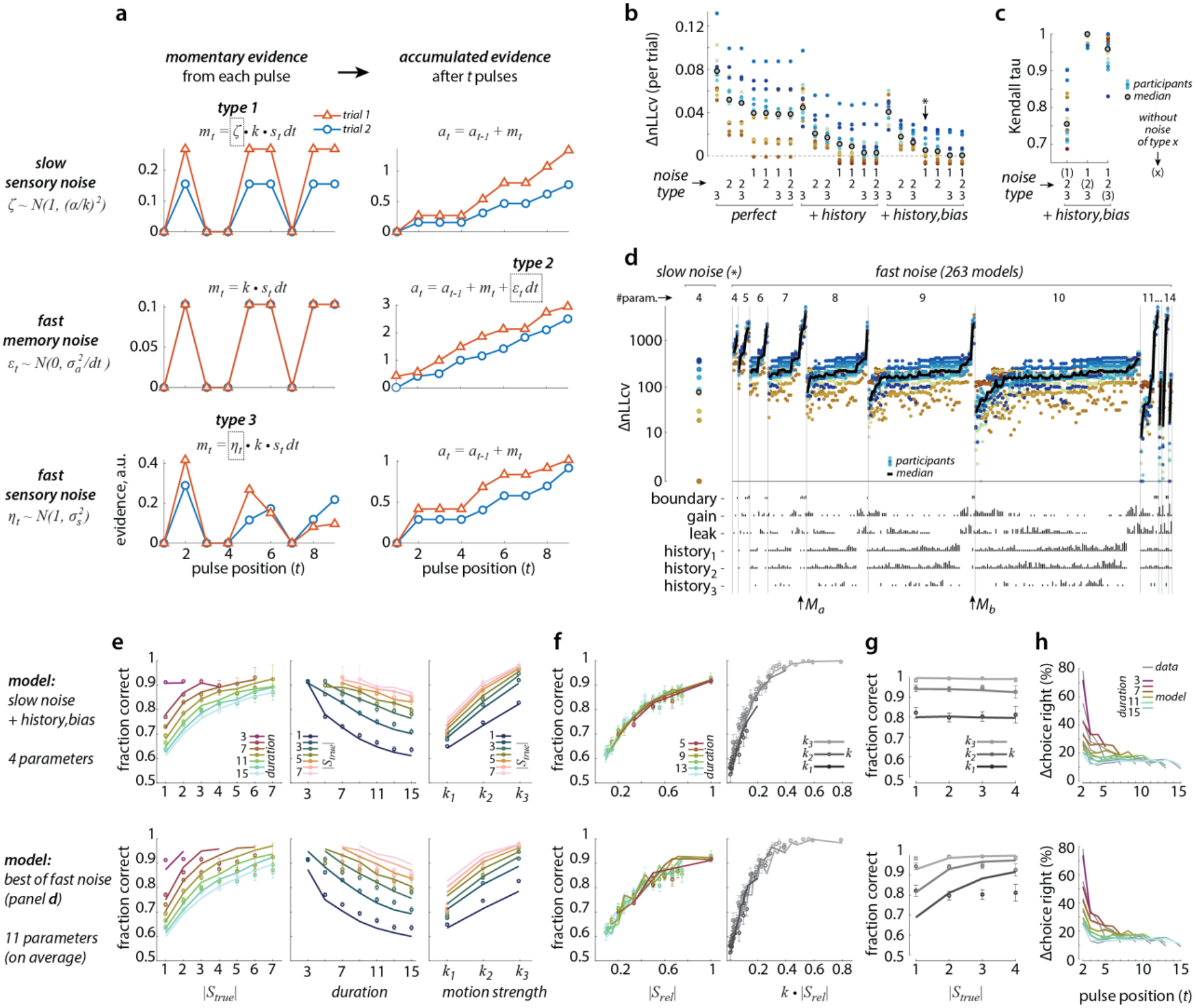
Slow noise explains Weber’s law. **a**, Mechanistic models of accumulation of evidence. Variability in choices results from slow sensory noise, which is added to the momentary evidence and varies across trials, but not slots (top), or from fast noise, which varies across trials and slots and is added to the accumulated (memory noise; middle) or the momentary evidence (sensory noise; bottom). Red and blue: two example trials. **b**, Fit quality (ΔnLLcv: cross-validated negative log-likelihood, relative to the best fast noise model in **d** per participant) for different combinations of noise types (colored points: participants, black points: median over participants). Better models have lower scores. For each combination of noise types, we tested a model where accumulation was perfect (left), that included the history mechanism (middle, see Fig. 3c), or history and a bias term (right). All best models include slow noise (type 1). **c**, Contribution of each noise type on predicted choices for the model with history, bias, and all noise types (rightmost model in **b**). We set one noise type to zero (brackets at bottom) and compared the resulting model to the original one. Correlations close to 1 (Kendall tau) imply that the particular noise type contributes little to variability in choices. **d**, Fit quality (as in **b**) for a model based only on slow noise (left, * in **b**) and models based on fast sensory noise, fast memory noise, and bias and different combinations of augmentation mechanisms (gray vertical bars: number of parameters assigned to a mechanism; no bar: mechanism not included). Arrows at bottom: perfect accumulation to a time-independent sticky bound (M_a_) and a collapsing sticky bound (M_b_). Participants are colored from best (red) to worst (blue) based on ΔnLLcv for the slow noise model. **e-h**, Analogous to Fig. 2d-f for the slow noise model in **d** (left) and the best fast noise model (chosen for each individual). Error bars represent 95% confidence interval.

The fits of these stochastic models show that variability in choices primarily reflects slow sensory noise. The best fits are consistently obtained with models that incorporate slow sensory noise, irrespective of whether they accumulate evidence perfectly, or are provided with a history mechanism or a bias term (Fig. 4b, models including “type 1” noise). Likewise, a model that incorporates all three noise types, as well as history and bias mechanisms, primarily relies on slow noise to fit the data (Fig. 4c). We removed one noise type at a time from this model, without refitting it (Fig. 4c, parenthesis: noise that was removed) and computed the non-linear correlation (Kendall’s tau) between the new and original probabilities for the model to make the same choices as participants did (Fig. 4c). Across participants, variability in model choices is dominated by slow noise (lower correlation), with a much smaller contribution from fast sensory noise and an almost vanishing contribution from fast memory noise.

To validate the critical role of slow noise in explaining choice behavior, we also fit participants’ behavior with a large family of stochastic models based on accumulation of true evidence that only included fast sensory and fast memory noise, but incorporated all possible combinations of augmentation mechanisms considered above (Fig. 4d; models are sorted horizontally based on their total number of parameters, #param; and based on their median, cross-validated negative log-likelihood relative to the best fast noise model per participant, black curve). To further increase the power of these mechanisms, here we allowed them to have rich time-dependencies, for example to account for a strongly time-dependent boundary, or a switch from leaky to unstable integration within a sequence. We allowed the three weights defining the history mechanism (Fig. 3c) to have independent time-dependencies, resulting in a total of 6 possible augmentation mechanisms (Fig. 4d: boundary, gain, leak & history 1-3). We assigned a fixed number of parameters (between 4-14, including noise terms and bias) among mechanisms in a combinatorial fashion, as to include all possible ways to distribute parameters across mechanisms. Any single mechanism could express a richer time-dependence, and thus potentially better account for the data, the more parameters were assigned to it (Fig. 4d, bottom; length of grey bars: number of parameters per mechanism). Mechanisms that were assigned no parameters were not used in that model (Fig. 4d, bottom: no gray bar at the corresponding combination of model and mechanism). Overall, we tested a total of 263 fast noise models and compared them to a simple, 4-parameter model based on slow sensory noise, augmented with a history and bias mechanisms (Fig. 4d; left-most points; same model as in Fig. 4b, asterisk).

The performance of the fast noise models varies depending on their structure and number of parameters (Fig. 4d, position along x-axis). The best performing models of this type have 11 parameters on average across participants and combine a time-independent history mechanism with time-dependent leak and gain mechanisms, whose time-courses are somewhat similar across participants (Fig. S4). This structure is similar across all the highest performing fast noise models, irrespective of their total number of parameters. Models that implement a boundary that is low enough to be hit on a meaningful number of trials consistently fare poorly (Fig. 4d, gray bars along the row for boundary). Indeed, when the boundary level is unconstrained during model fitting, the inferred level is so high that the boundary is essentially never hit (Fig. S5c; similar results as for the models in Fig. 3e,g; + bound). We verified that this finding does not reflect a limitation in our fitting procedure (Fig. S5a,b). Rather, several prominent features of the data are simply incompatible with a bounded accumulation process (Fig. 2&3). Indeed, models with even moderately lower boundary level predict strongly decaying psychophysical kernels at all sequence durations (Fig. S5d), which are inconsistent with the approximately constant, positive kernel values we observed in the data for long sequences (Fig. 3a; Fig. S6 all participants).

Even though the best fast noise models achieve better overall fit quality than the simple slow noise model (Fig. 4d, y-axis), they fail to reproduce Weber’s law in the participants’ behavior (Fig. 4e-g, bottom). The best fast noise model does predict that performance decreases with duration for sequences with fixed true evidence, but overall fails to reproduce the exact relation of true evidence, duration, and performance that is characteristic of Weber’s law (Fig. 4e, bottom). This failure is particularly obvious on no-switch trials, for which the fast noise models invariably make the wrong prediction that more pulses lead to better performance (Fig. 4g, bottom). It is conceivable that a fast noise model could reproduce behavior on no-switch trials if it were fitted only to them, for example by implementing a leak so strong that any pulse is “forgotten” by the time the next pulse is shown. Such a model, however, would then fail to reproduce the observation that on all the other, much more numerous, trials performance does improve with true evidence (Fig. 4e, left).

The simple slow noise model instead reproduces all manifestations of Weber’s law in our data (Fig. 4e-g, top). In particular, slow noise provides a straightforward explanation for the saturation of performance on no-switch trials. When each pulse in a no-switch trial is corrupted by the exact same noise, the sign of the accumulated evidence on any given trial is fully determined by the very first pulse (Fig. 4a, top-left), meaning that the resulting choice will not depend on the number of shown pulses. The slow-noise model explains Weber’s law with far fewer parameters than the best fast noise models (4 vs. 11 parameters, average over participants). Both slow and fast noise models capture the psychophysical kernels (Fig. 4h, Fig. S6), suggesting that these kernels and Weber’s law (Fig. 4e-g) reflect different underlying mechanisms. Indeed, in the slow noise model, 2 parameters alone (bias and noise) are sufficient to account for Weber’s law, whereas the other 2 parameters (history mechanism) account for the psychophysical kernels (not shown).

This model comparison implies that slow noise is necessary and sufficient to explain Weber’s law in our data. Importantly, the best fast noise models for any given participant converge to similar solutions with different combinations of augmentation mechanisms (Fig. S7) and in 11 participants achieve overall better quantitative fit quality than the simple slow noise model (Fig. 4d), confirming that their inability to reproduce Weber’s law reflects a fundamental limitation of these models (the lack of slow noise), not a failure in our fitting procedure.

### Dynamics of evidence accumulation

While the above analyses show that models based on slow and fast noise produce distinguishable patterns of choices in our task, they provide little insight into how each model exploits the noise and augmentation mechanisms it is provided to produce its choices. In particular, it is not clear if the internal dynamics in these models differ in any key aspects that could be validated experimentally with recordings of neural activity, in areas thought to compute or represent the latent decision-variables contributing to a choice (*67, 147, 148*).

To address this issue, we first considered model dynamics for a few example sequences (Fig. 5a,b). A trivial difference between models can be seen in the time-courses of accumulated evidence on single trials, which in fast noise models are contaminated by noise varying on faster timescales than for slow noise models (Fig. 5a; fast noise is sampled multiple times within a pulse or pause). A more meaningful difference becomes apparent when considering the predicted distributions of accumulated evidence across many presentations of the same sequence, which can have very different time-dependent mean and variance across slow and fast noise models (Fig. 5b, middle vs. bottom). These differences would be reflected in the firing rates of neurons that represent such a decision variable (*67, 147, 148*).

**Figure 5:**
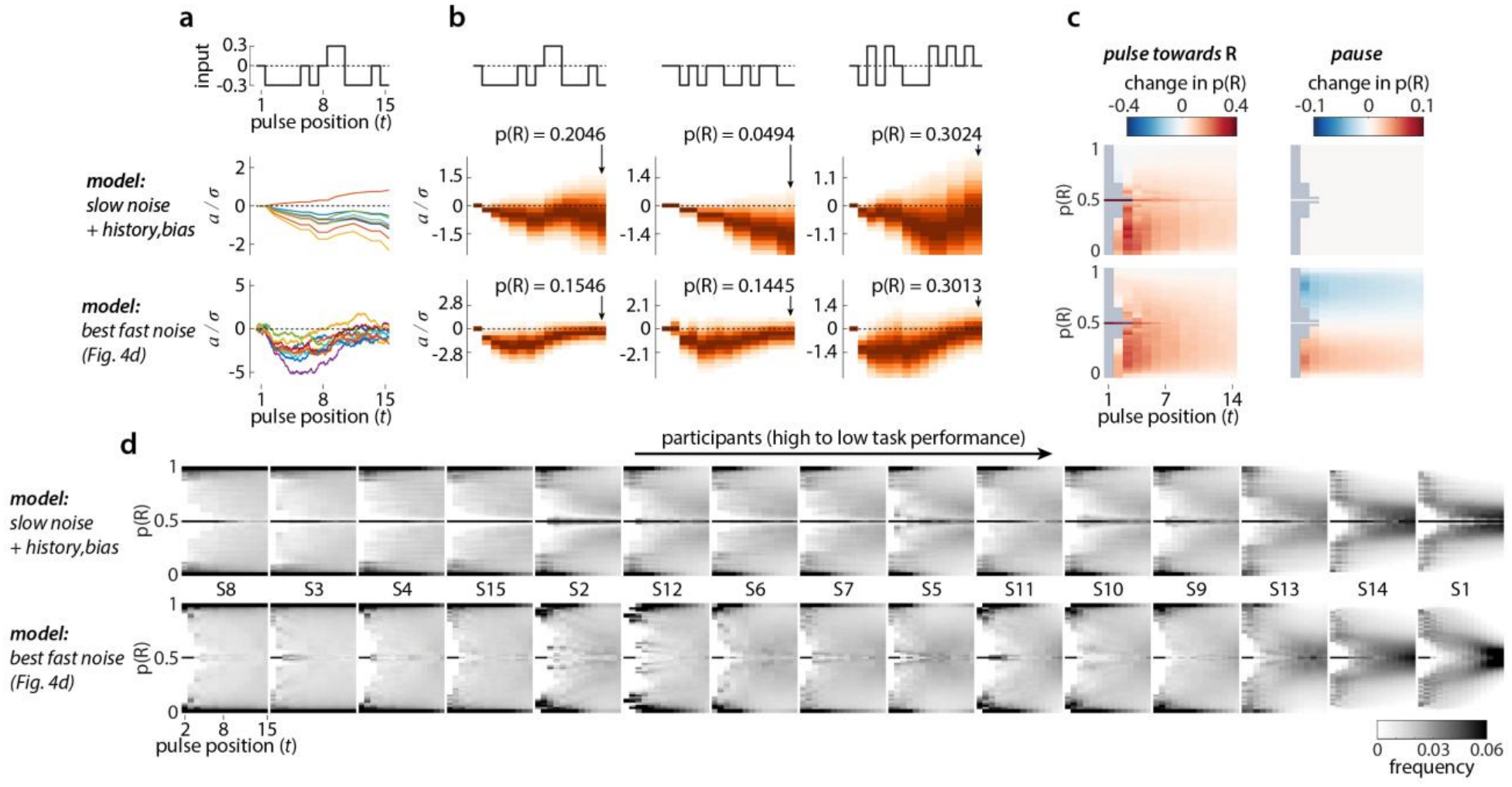
Dynamics of evidence accumulation for slow and fast noise models. Simulations based on the fits of the slow noise model and the best fast noise model for participant P1 (top and bottom rows in each panel). **a**, Simulated time-course of accumulated evidence *a* (normalized by overall noise standard deviation; see Methods) for an example sequence. Each curve shows one trial simulated with different draws of the slow noise (middle; drawn once per trial) or fast noise (bottom; drawn 100 times per slot). **b**, Predicted time-dependent distributions of accumulated evidence for three example sequences (in the limit of infinite trials; color: probability density of accumulated evidence; dark: high density). In the absence of a choice bias, the probability of a rightward choice p(R) is given by the mass of the distribution lying above zero (dotted line). Distributions with different time-courses across models can lead to similar p(R) at the end of the sequence (arrows). **c**, Dynamics of evidence accumulation, shown as the change in p(R) caused by a pulse to the right or a pause, conditional on pulse position in the sequence and p(R) before the pulse. Changes are averaged over sequences, pulse strengths, and participants. **d**, Histogram of p(R) values (gray level) as a function of pulse position, averaged over sequences and pulse strengths. Participants are sorted by their average task performance. The two models show substantial agreement in the predicted p(R) histograms and how they differ across participants.

The predicted likelihood of a choice, however, reflects the dynamics of both the mean and variance of the accumulated evidence, meaning that rather different dynamics can still result in the same likelihood of a choice at the end of a sequence (Fig. 5b, arrows). Indeed, when averaging across all sequences used in an experiment, the slow and fast noise models make very similar predictions about how the likelihood of a rightward choice, p(R), varies across participants (Fig. 5d). The models thus use their distinct noise and augmentation mechanisms to produce a decision-variable with different dynamics, but that overall result in similar choice likelihoods.

A further, consistent difference in the dynamics of slow and fast noise models becomes apparent when considering how the predicted likelihood of a choice is modified by a single pulse or a pause (Fig. 5c). We computed the average effects of a pulse or pause across sequences and participants, conditional on when it occurs in a sequence and the accumulated evidence preceding it (Fig. 5c, horizontal and vertical axes; see Methods). In both slow and fast noise models, a single pulse to the right on average results in an increase in the likelihood of a rightward choice, p(R), whereby the increase is strongest if the pulse appears early in the sequence and when accumulated evidence preceding it favors the left choice (Fig. 5c; pulse towards R: left and bottom in each panel). However, the models differ fundamentally in the predicted effect of a pause—in the slow noise model, a pause leaves the likelihood unchanged, whereas in the fast noise model it consistently reduces the difference in the likelihood of the two choices (Fig. 5c, bottom right: the change induced by the pause pushes p(R) closer to 0.5). Fits of a model that incorporates both slow and fast noise mostly rely on slow noise, and in most participants infer parameters and dynamics that closely match those in the slow noise model (Fig. S9; see also Fig. 4c). More generally, these analyses provide a compact, unified description of model dynamics that is independent of noise type and augmentation mechanisms, and thus suitable to compare the choice-relevant dynamics of very different models on an equal footing.

### Slow noise primarily reflects internal processes

Having established that performance in our task is limited by slow noise, we aimed to determine its origin. Specifically, we distinguish contributions to slow noise that reflect variability in the physical properties of the employed stimuli, from those resulting from internal processes that are independent of the external stimuli. In a separate set of behavioral sessions, participants performed the above task on a set of 120 short sequences (Fig. 6a, rows) that were each repeated 60 times (Fig. 6a, columns). We employed motion pulses of low motion strength, resulting in variable choices for repeated presentation of the same sequence (Fig. 6a, color). We fit the resulting variability in choices with a model that incorporates three types of noise: trial noise, drawn separately for each presentation of each sequence; block noise, drawn once for each block containing a single presentation of each sequence; and stimulus noise, which is drawn for each sequence, but is constant over all presentations of a given sequence (Fig. 6b). Trial and block noise likely reflect internal processes, whereas stimulus noise captures external contributions.

**Figure 6:**
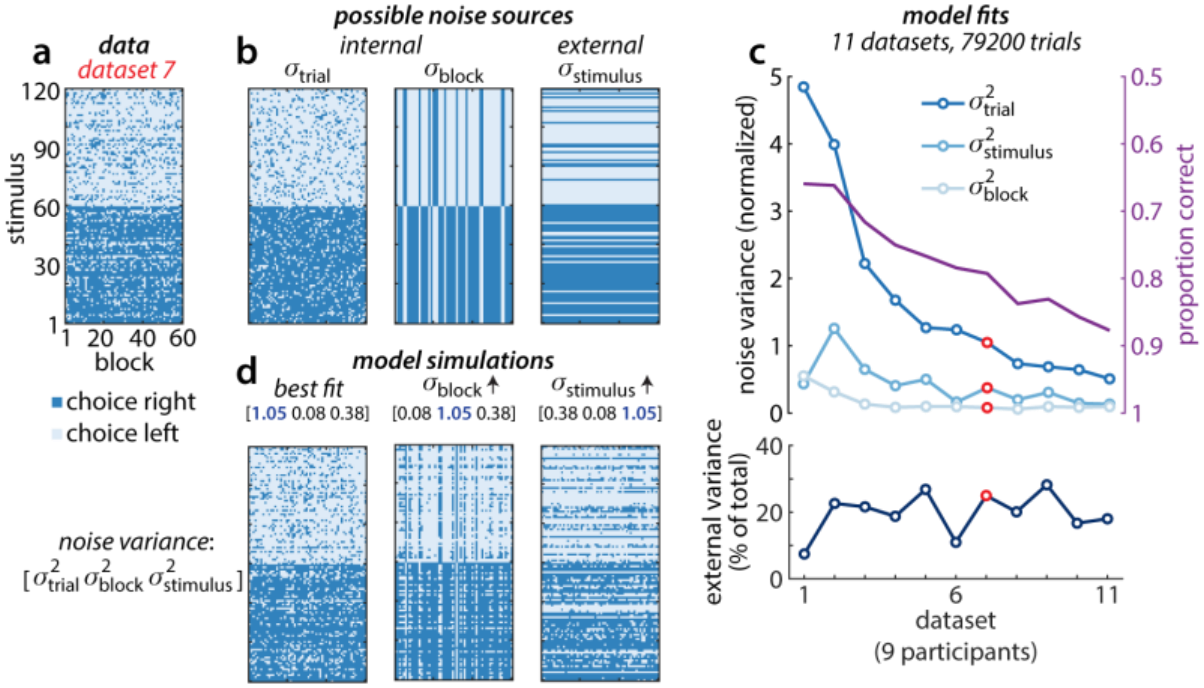
Slow noise primarily reflects internal processes. **a**, Example dataset for a single participant involving repeated presentations of identical, short sequences. Each sequence contained a single pulse to the left or right (top and bottom halves) in the second slot and was repeated 60 times (horizontal axis). Choices were variable for identical sequences (color). **b**, Simulated data for three scenarios, where choice variability reflects one of three types of noise: trial-by-trial (left); block-by-block (middle); or stimulus-by-stimulus (right). Trial and block noise are internal, stimulus noise is external. **c**, Estimated noise variances for all datasets and participants (top) and fraction of variance due to external noise (bottom). **d**, Simulated data based on the parameters of the best fit for the example dataset in **a** (noise variances in brackets). Simulations with the fitted parameters, where trial noise dominates, qualitatively reproduce the structure of variability in the measured data (left). Switching the variance of trial and block noise (middle) or trial and stimulus noise (right) results in marked structure along columns (middle) or rows (right) that is not observed in the data (**a**).

The fits of this model (Fig. S8) reveal that variability in choices primarily reflects internal processes, with the dominant contribution coming from trial noise (Fig. 6c, top). On average across participants, external contributions account for only 19.65% of the overall noise variance (Fig. 6c, bottom). Consistent with the model fits, simulated choices based on variances of block or stimulus noise higher than those we estimated do not match the qualitative features of the data (Fig. 6d). Notably, block and stimulus noise, by definition, only reflect slow noise, whereas trial noise could reflect contributions from both slow and fast noise. However, above we showed that the contribution of fast noise is small (Fig. 4b,c; see also Fig. S9), implying that trial noise itself also primarily reflects slow noise and, in turn, internal processes predominantly account for slow noise (see Methods).

### Performance saturation as a manifestation of Weber’s law

One of the most striking consequences of slow noise in our task is the saturation of performance on no-switch trials (Fig. 4g). While no-switch trials represent only a small fraction of all sequences in our task, their properties arguably match the contingencies in many perceptual decision-making tasks more closely than the much more frequent sequences containing one or more switches in direction. For example, in the widely used random-dots task, motion direction and strength are fixed throughout a trial, as is the case in no-switch trials. Yet, performance in the random-dots task differs from that on no-switch trials in an important way—performance shows a prominent improvement as stimulus duration is increased, an effect not seen in no-switch trials (*36, 68*). Performance on random dots does eventually saturate, but only at comparatively long durations, especially for weak motion strengths.

We find that this discrepancy can easily be explained by assuming that momentary evidence in the random dots task is corrupted by a combination of slow and fast sensory noise. Indeed, by construction, random-dot stimuli are thought to result in a motion input that is dominated by fast noise, especially for low motion strength. A model of perfect accumulation that operates on evidence corrupted by both (external) fast noise and (internal) slow noise naturally predicts the key features of behavior on the random dots task (Fig. 7). For short stimuli, performance is limited by fast noise, which can be effectively “averaged out” by accumulating evidence for longer, leading to initial gains in performance (Fig. 7, left). Unlike fast noise, slow noise cannot be averaged out by longer accumulation. As a result, at long durations performance is increasingly limited by slow noise and performance saturates. Critically, saturation in this model is not the consequence of a boundary that terminates the accumulation early, but rather a consequence of performance limiting slow noise, and thus a manifestation of Weber’s law.

**Figure 7:**
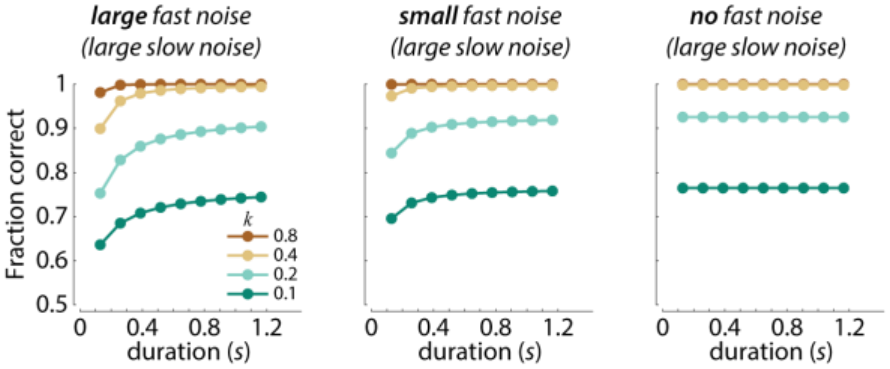
Performance saturation as a manifestation of Weber’s law. We simulated performance of a model that combines slow and fast noise and varied the relative amplitude of the two types of noise. We considered only no-switch trials (motion direction fixed within a trial, either to right or left) with no stationary periods. In the presence of fast noise, such sequences result in momentary evidence of similar statistics to that resulting from the classic random-dots stimulus. When fast noise is large, performance improves as stimulus duration is increased, as the longer duration allows the fast noise to be averaged out (left). For longer durations, performance is increasingly limited by slow noise, which cannot be averaged out, resulting in a saturation of performance at a level dependent on motion strength. As the relative contribution of fast noise is reduced, the gain in performance for longer stimulus durations is reduced, as slow noise becomes performance limiting already at shorter durations (middle). In the absence of fast noise, performance is independent of duration and only reflects motion strength (right; as we observe on no-switch trials in the data, Fig. 2c).

## Discussion

Our experiments provide strong support for the hypothesis that Weber’s law reflects correlations in the momentary evidence underlying a perceptual judgment, as originally proposed by Treisman in 1964. Many perceptual decision-making paradigms are not well-suited to identify such correlations, because they study decisions that are not based on “discrete” samples of evidence. Our paradigm addresses this shortcoming by employing sequences of pulsatile evidence varying in strength, which can directly reveal several related manifestations of Weber’s law. We find that the correlations leading to Weber’s law reflect processes that are internal to the brain, as opposed to the properties of the external stimuli.

This explanation of Weber’s law in terms of correlated momentary evidence generalizes to domains beyond the temporal accumulation of evidence. In its most general formulation, Weber’s law states that the coefficient of variation of a perceptual judgment is an invariant quantity, meaning that the standard deviation of a percept is proportional to its mean. This condition can be fulfilled for judgments about the mean of a quantity that rely on the accumulation of separate samples of evidence, if variability is correlated across samples (*135, 136*). For example, Weber’s law can arise in numerosity judgments from correlations across low-level sensory responses representing the individual items in a visual display, and in weight judgements from correlations across different involved muscle groups. Neurons in higher-level areas that accumulated such correlated evidence would in turn show tuning functions whose standard deviation scales with the mean (“logarithmic” tuning), a phenomenon observed in humans and animals (*1*–*9, 11*) and thought to provide a neural correlate of Weber’s law (*10, 12*).

Our findings are consistent with a specific mechanism leading to correlated evidence over time, slow noise, that is an integral component of the process of evidence accumulation. The significance of slow noise in capturing variability in behavior establishes strong links between the literature of Weber’s law and that on evidence accumulation. In its implementation, slow noise is equivalent to drift-rate variability, which has been used in many past models of decision making, either as a source of variability in ballistic accumulator models, or in conjunction with fast noise in drift-diffusion models. A substantial body of work has led to the conclusion that, in many experimental settings, a source of noise correlated over time is necessary to quantitatively explain behavior (*16, 34, 35, 58, 110, 143*). Yet, “the assumption that drift rate varies from trial to trial has been controversial” (*35*), with prominent contributions to the literature on decision-making forgoing drift-rate variability when modelling accumulation of evidence (*36, 56, 149*).

Notably, even models of accumulation without drift-rate variability often incorporate alternative mechanisms that could reproduce some of the consequences of slow noise. Many past accounts of perceptual decisions are based on the accumulation of a form of relative evidence (*13, 26, 36, 42, 43, 63*– *76*), thus implicitly incorporating Weber’s law through the definition of the evidence and sidestepping the need to directly implement slow noise. Other quantitative accounts of the accuracy or confidence of decisions require some parameters of the decision process, like the height of a decision boundary or the starting point of the accumulation, to vary from trial-to-trial (*26, 35, 55, 82, 143, 150, 151*), thus introducing a source of slow variability that in some settings can approximate the effects of slow noise. Notably, studies of Weber’s law may also include some form of trial-by-trial variability in their mechanistic models, yet its role in explaining Weber’s law is typically not discussed (*26, 43, 152*). Previous studies on rodents based on pulsatile evidence that carefully characterized the properties of the noise underlying variability in decisions found an approximately linear relation between the mean and the standard deviation of the accumulated evidence, consistent with Weber’s law (*58, 110*). The authors interpreted this relation as reflecting a source of noise acting after the accumulation process, but arguably a combination of fast noise and drift-rate variability in the accumulation would provide a more parsimonious explanation of their findings.

While slow noise appears to be the main contributor to behavioral variability in our task, fast noise may play a stronger or even dominant role in other experimental settings and species. The relative influence of slow noise is likely to be reduced if fast, uncorrelated noise is injected through the external stimuli, as in the random-dots task (*64, 65, 114, 116, 145, 153*). Variability in choices could then mostly reflect the features of the fast noise. Experimental settings for which behavior departs from Weber’s law may also reflect a relatively larger net contribution of fast compared to slow noise. Many such departures have been reported, for instance at very low stimulus intensities (*154*–*158*). In many settings, both fast and slow noise can be expected to be required to quantitatively explain all aspects of behavior, like accuracy, performance, or reaction times on correct and error trials (*34, 35*).

However, the contributions of fast and slow noise can be difficult to distinguish in many experimental settings. Previous comparisons between drift-diffusion models (DDM) and linear ballistic accumulators (LBA) have found both to provide reasonably good accounts of behavior (*99*–*101, 146*). However, these studies considered DDMs augmented with slow noise and/or employed stimuli containing external fast noise. In contrast, we show that the effects of internal fast and slow noise can be distinguished in a task like ours that relies on pulsatile evidence without introducing additional fast noise through the external stimuli.

The conclusion that behavioral variability may often reflect both fast and slow noise prompts a re-interpretation of the common, but rather puzzling, observation that choices appear to deviate from optimal accumulation of evidence for longer stimulus durations. For example, in the random-dots task, monkeys’ performance improves with increasing duration for short stimuli but then saturates for stimuli longer than about 400 ms, even when the motion strength is weak (*68*). Similarly, rats’ performance in an olfactory discrimination task saturates beyond 200-300 ms (*73, 159*). Mendonca et al. call this saturation a “widely observed but not well-understood phenomenon” (*160*). Past explanations of this saturation have relied on the existence of a decision-boundary, which for long stimuli can terminate the accumulation process well-before the end of the stimulus. Our findings provide an alternative explanation–if both fast and slow noise contribute significantly to variability, performance improves with increasing duration for short stimuli, as fast noise is progressively averaged out, whereas for longer stimuli performance saturates, as variability is dominated by slow noise that cannot be averaged out (Fig. 7). This apparent transition from accumulation to saturation also marks a transition from a regime in which Weber’s law does not hold to one in which it does.

In our task, additional evidence that participants do not employ a decision boundary comes from the psychophysical kernels, which show that all pulses in a long sequence have a similar weight on choice. For short stimuli, we do find a strong primacy effect (early pulses have a larger weight on choice than late ones), which past studies have taken as evidence of a decision-boundary (*68, 131, 161*). Our modelling, however, shows that the properties of the psychophysical kernels primarily reflect a history mechanism, which acts on the evidence before the action of an unbounded, essentially perfect accumulation process. A variety of mechanisms could contribute to the history mechanism (*162, 163*) we inferred, including the filtering properties of individual neurons (*164*) or sensory adaptation (*165*–*167*), which is widespread across sensory areas. Such mechanisms are typically not included in models of decision making and may thus potentially account for some of the properties of psychophysical kernels that in past studies have been interpreted as reflecting a decision-boundary.

Our finding that accumulation of evidence in our task is close to perfect is consistent with the conclusions of the seminal work by Brunton and collaborators (*56*), whose task based on pulsatile evidence provided the inspiration for our paradigm. Remarkably, our two studies both found that participants do not implement a decision boundary, even though we reached very different conclusions about the nature of the noise driving variability in behavior. Whereas the model by Brunton and collaborators, which forms the basis for a number of follow-up studies (*57, 59, 60, 110, 112, 168*), only implemented fast sensory and fast memory noise, we found that performance is largely limited by slow noise. However, as mentioned above, follow-up studies employing the Brunton et al. paradigm (*58, 110*) did reveal features of the behavior that, in light of our findings, seem best explained by a dominant role of slow noise, suggesting a convergence in the findings of these two lines of research.

On the other hand, our finding that Weber’s law holds for a behavior that relies on unbounded evidence accumulation and is limited by slow noise is at odds with a related, alternative explanation of Weber’s law by Pardo-Vazquez and colleagues, which relies on a bounded accumulation of evidence contaminated by fast noise (*52, 169*). This alternative explanation is notable in that it attempts to link Weber’s law to the dynamics of the underlying decision processes, like we do here. Pardo-Vazques and colleagues, unlike us, employed continuous evidence in a “reaction-time” paradigm, where stimulus duration was not controlled by the experimenter, but rather participants could indicate their choices at any time after the onset of the stimulus. In such settings, participants necessarily must employ an internal mechanism like a boundary to terminate the evidence accumulation and initiate the choice (*33*). The model by Pardo-Vazques et al. relies critically on (fast) Poisson noise, whose standard deviation is chosen to scale linearly with the strength of the evidence. It appears likely that slow noise that is independent of stimulus strength, as we use it here, would also explain the observations by Pardo-Vazques et al. Past work has shown that these two scenarios can potentially be distinguished by considering the distribution of reaction-times on error trials (*34, 35*), which however were not examined by the authors.

Beyond providing insights into the origin of behavioral variability and Weber’s law, an adequate account of the properties of the noise in evidence accumulation is an important step towards understanding the neural computations of decisions. Models of decision-making reveal unobserved, latent variables that can be correlated with neural activity at the single neuron and population level (*36, 70, 71, 121, 148, 170*). We find that the dynamics of key latent variables differs for the best models of fast or slow noise (Fig. 5b-c), meaning that any conclusions about the role of single neurons or brain areas in the decision process could depend on the properties of the modelled noise. Yet, neuroscience studies often forgo a systematic model selection step that could identify the relevant noise types, relying instead on models of evidence accumulation emphasizing the role of fast noise (*33*–*35, 55, 56, 79*–*87*), even in experimental settings where such noise appears to be inadequate or insufficient to explain the observed behavioral variability (*57, 59, 60, 110, 112, 168*).

While behavioral observations point to a dominant role of slow noise in decision-making, the neural mechanisms leading to this type of noise remain a matter of debate. Several processes that could contribute to slow noise have been proposed, including suboptimal inference (*141, 171, 172*), computation noise (*173*), learning from feedback (*108*), attentional modulation (*174*–*176*) or other changes in internal state (*39, 77, 172, 177*–*180*). Potential neural correlates of noise resulting from some of these processes have been observed across several brain areas in the form of variability at slow timescales in the responses of single neurons and populations (*135, 136, 142, 176, 181*–*183*). Internal sources of fast noise, like Poisson-noise in the spiking of single neurons, may instead contribute only little to variability in behavior (*135, 136, 141, 142*).

## Supplementary Materials

Supplementary Figures S1 to S9

Methods

Appendix 1: Equivalent formulations of Weber’s law

Appendix 2: Separable effects of two axes of difficulty

References (*184–205*)

## Author Contribution

V.M. and V.S. conceived the project and designed the experiments and the methods. V.S. performed the data acquisition, modeling and analysis. A.P. contributed to the design of the behavioral models. S.A. contributed to data analysis for the distinction of internal vs. external noise sources. V.M. and V.S. co-wrote the manuscript with input from A.P.

## Consent to Participate Declaration

All experiments were approved by the Cantonal Ethics Committee of Zurich. Informed consent was obtained from all human research participants.

## Supplementary Figures

**Supplementary Figure 1:**
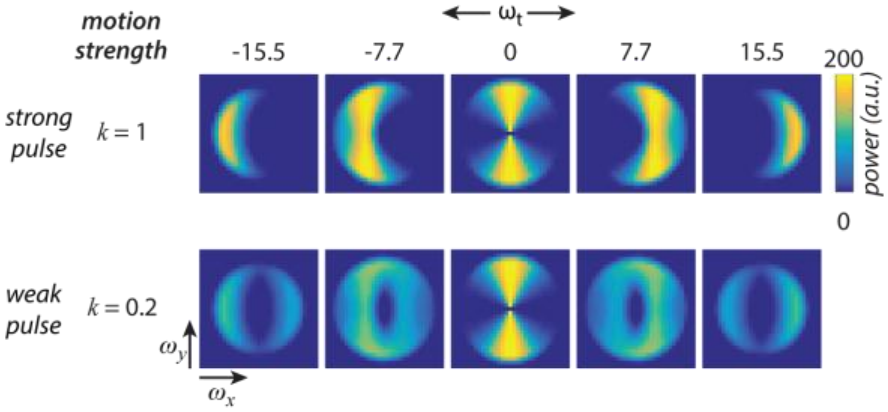
Construction of motion pulses. Motion pulses were constructed by filtering white noise in 3d-Fourier space. Fourier space is spanned by two spatial frequency axes *ω*_*x*_ and *ω*_*y*_and the temporal frequency axis *ω*_*t*_. Images show the filters used to create strong and weak pulses (top and bottom). Each image represents filter power (color) in a 2d-slice through 3d-Fourier space at a particular value of *ω*_*t*_ (expressed in Hz). In the case of *k*=1 (top), the filter extends around a single plane through the origin. The orientation of highest slope of the plane (along the *ω*_*x*_ axis) determines the direction of motion of the pulse, whereas the slope of the plane determines the speed of motion (larger slope corresponds to faster motion). Weaker pulses are based on the superposition of two filters corresponding to motion in opposite directions (bottom). The relative power within the two planes determines the motion strength of the resulting stimulus. Notably, by design the superposition of two filters does not result in the perception of transparent motion in opposing directions, but rather in the perception of weak motion in the direction of the dominant filter. The planar filters were multiplied with a smooth spherical filter to limit the range of spatial frequencies in the resulting visual stimulus. Such low-pass filtered planar filters are thought to approximate the receptive fields of pattern-direction selective units in primate visual area MT.

**Supplementary Figure 2:**
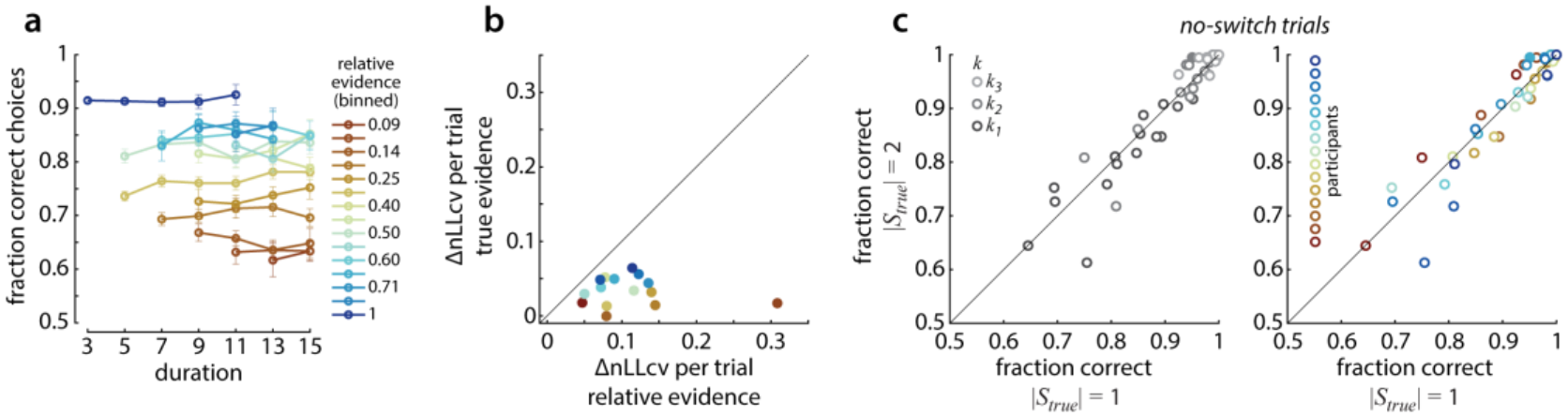
Performance reflects relative evidence. **a**, Fraction of correct choices as a function of binned relative evidence (color) and duration. When expressed as a function of relative evidence (as opposed to true evidence, Fig. 2a), task performance does not markedly depend on duration. Error bars represent 95% confidence interval. **b**, Fit quality (cross-validated negative log-likelihood per trial, relative to the best fast noise model in Fig. 4d per participant) for the model of behavior based on weighted relative evidence (horizontal; Fig. 2g-i) and weighted true evidence (vertical, Fig. 2d-f). Lower scores indicate a better fit. For all participants, the model based on relative evidence achieves better fit quality than the one based on true evidence. **c**, Fraction correct choices on no-switch trials of duration 3, for absolute true evidence equal to 1 vs. 2 (horizontal vs. vertical axes), separated by motion strength and participants. Color indicates motion strength (left) or participant (right). Filled color marks points with a significant difference between performance for true evidence 1 and 2 (both one-tailed and two-tailed two-proportion pooled z-test p<0.01). Across motion strengths and participants, adding a pulse to a sequence does not lead to a significant increase in performance on no-switch trials, consistent with behavior primarily reflecting relative evidence (**a**).

**Supplementary Figure 3:**
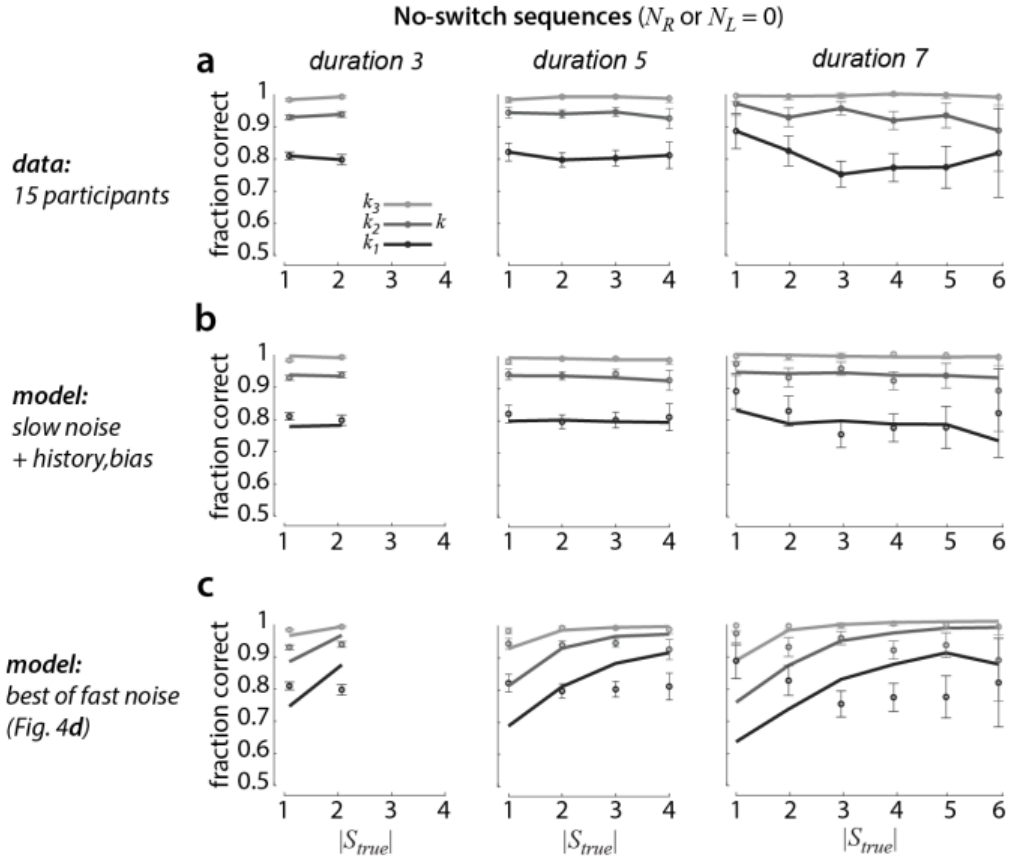
Performance on no-switch trials. Performance on no-switch trials, for which all pulses in the sequences move in the same direction. Analogous to Fig. 2c,f,i and Fig. 4g. **a**, Average performance across all participants (points and curves; error bars: 95% Cis). **b**, Model of slow noise (curves) and data from **a** (points), as in Fig. 4g, top. **c**, Best model of fast noise (curves) and data from **a** (points), as in Fig. 4g, bottom. We plot fraction correct as a function of true evidence (x-axis, here the total number of pulses in the sequence) for sequences of duration 3, 5, and 7. For longer sequences, the number of no-switch trials in the data set is too small to obtain reliable estimates of fraction correct. The best fast noise model (**c**, 11 parameters on average) consistently fails to capture performance on no-switch trials. In contrast, the slow noise model (**b**, 4 parameters) captures all qualitative features of behavior on no-switch trials.

**Supplementary Figure 4:**
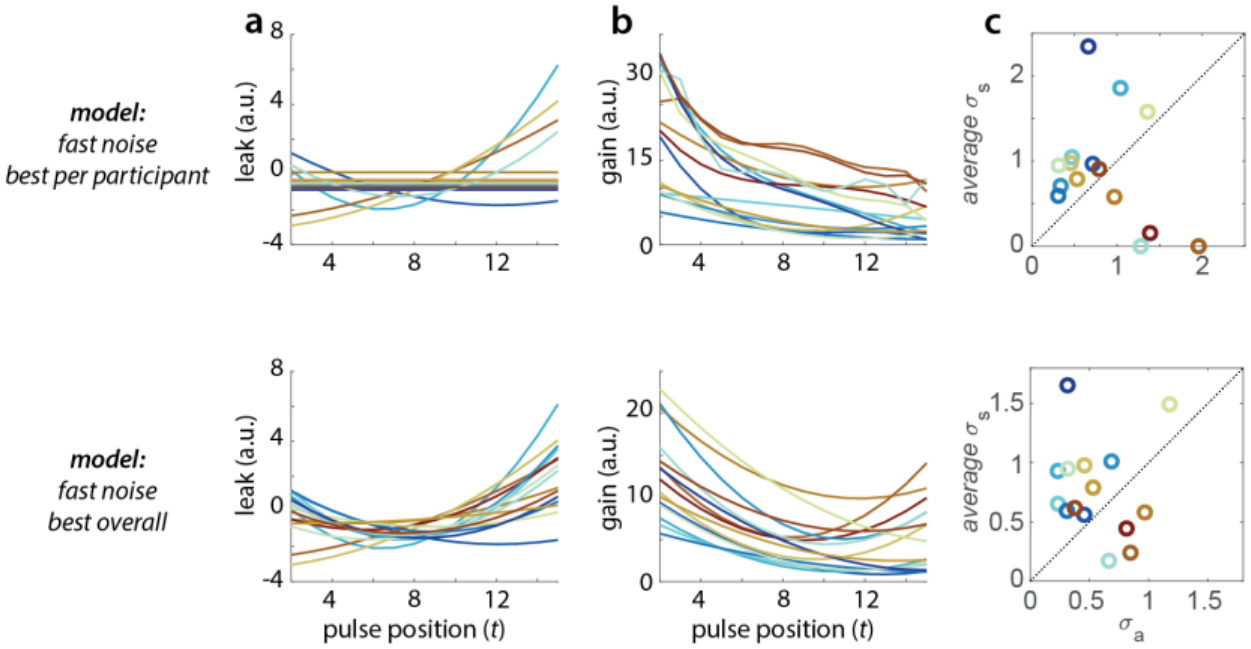
Mechanisms and parameters of the best fast noise models. Panels show augmentation and noise mechanisms for the best fast noise model for each participant (top; based on nLLcv, as in Fig. 4d) or for the overall best fast noise model across all participants (bottom; based on average nLLcv across participants). Different colors indicate participants, same conventions as in other figures. **a**, Leak mechanism, described as a time-dependent leak parameter controlling the evolution of the accumulated variable. Negative and positive values imply unstable/expanding or stable/contracting dynamics, respectively. **b**, Gain mechanism, described as a time-dependent gain parameter acting on the input pulses. Both the leak and gain mechanisms are parameterized as sums of Legendre polynomials. The number of parameters assigned to a mechanism (Fig. 4d, bottom; line length) corresponds to the number of employed polynomials. More parameters allow for more complex time-courses. **c**, Variance σ_a_ of the memory noise and time-averaged variance σ_s_ of the sensory noise. The variance σ_s_ is time-dependent because of the action of the time-dependent gain in **b**. Despite having somewhat different parameterizations, the two types of models retrieve similar leak and gain mechanisms and noise parameters for each participant.

**Supplementary Figure 5:**
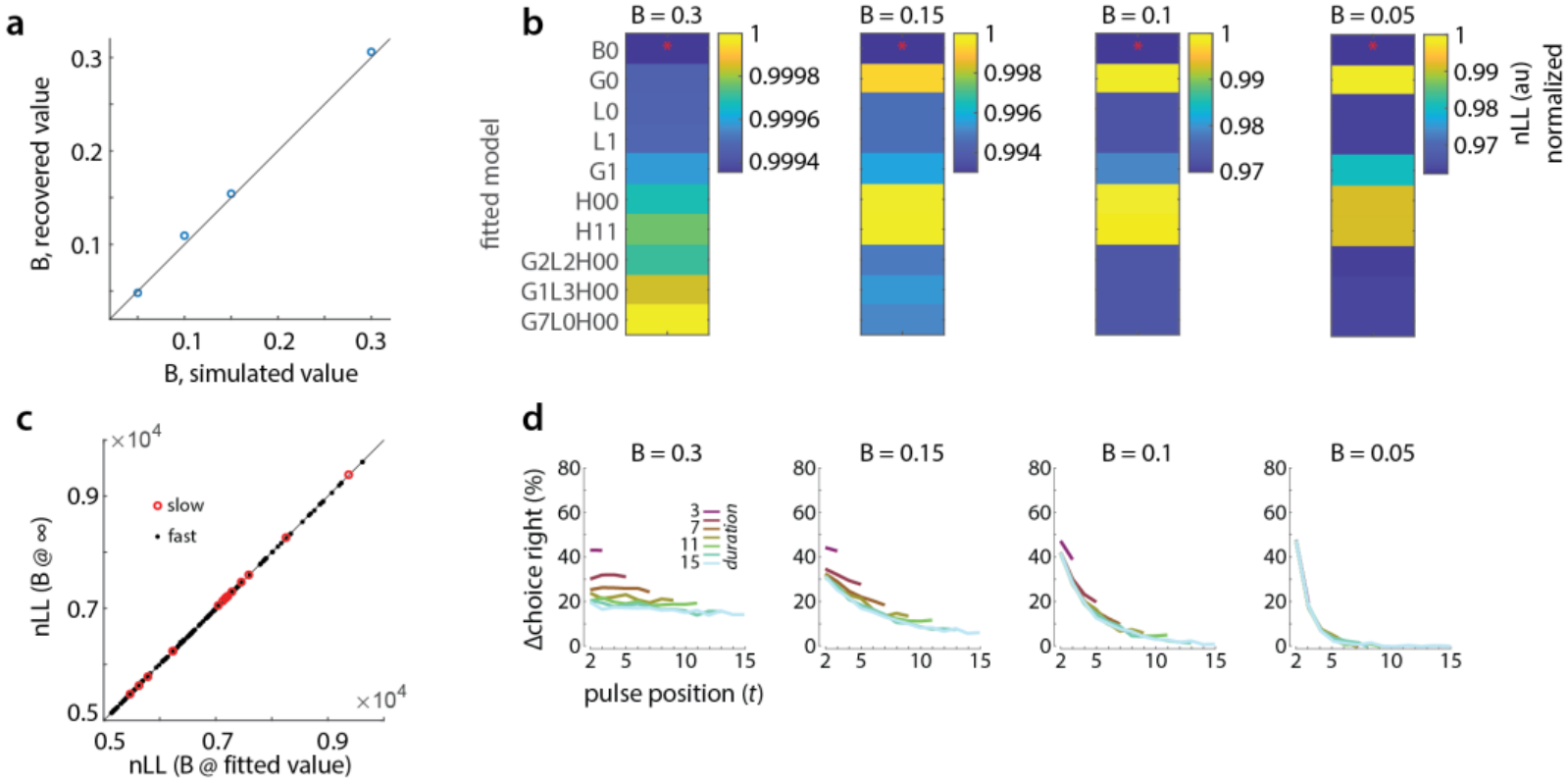
Fits and parameters of fast noise models with a decision boundary. **a**, Parameter recovery for a fast noise model with a fixed, time-independent boundary (model “B0”). We simulated choices for all the sequences of a participant and fitted the same model to the simulations following the procedure used for fits of the participants’ data. The fits correctly recovered the height of the boundary B used in the simulation. **b**, Model recovery for the model in **a**, for simulations based on the same four boundary heights B. We fitted 10 models to the simulations (labels on the left): the model used to simulate the data (B0) and 9 models lacking a boundary but provided with 1 or more other augmentation mechanisms. The model name determines the employed augmentation mechanism (L: leak; G: gain, H: history) and the order of the Legendre polynomials used to describe them (e.g. order 0: a constant value, 1 parameter; order 1: a line, 2 parameters; etc.). The history mechanism is parameterized with two polynomials describing the weight of a pulse of the same or different direction as the preceding pulse, relative to a pulse following a pause (e.g. S0x0: order zero polynomials for the weights of same and different direction pulses). We show 3 fast noise models based on multiple augmentation mechanisms: G2L2S0x0 is the best (median) fast-noise model across participants; G7L0S0x0 is the 2^nd^ best fast noise model and has the gain mechanism of the highest order among the 10 best models (G7: order 7); G1L3S0x0 has the leak\instability mechanism of the highest order among the 10 best fast noise models (L3: order 3). The fits consistently recover the original B0 model as the best model (red asterisk). Negative log-likelihood (nLL, color) is normalized per plot. **c**, Influence of the boundary for models of fast and slow noise that have a boundary fitted individually to the data of each participant (black and red). We assess boundary influence by comparing the nLL of the original fit to that obtained by setting the boundary to infinity, while keeping all other fitted parameters the same. In all models, the nLL remains unchanged, meaning that the boundary is unused. **d**, Psychophysical kernels for the B0 model in **a**. Lowering the boundary to a level that is hit on a substantial fraction of trials results in kernels that approach zero for longer sequences. In contrast, the kernels obtained on the participants are almost constant at a positive, non-zero value for long stimuli (Fig. 3a and Fig. S6). These analyses imply that accumulation of evidence in our participants is not terminated by a decision-boundary.

**Supplementary Figure 6:**
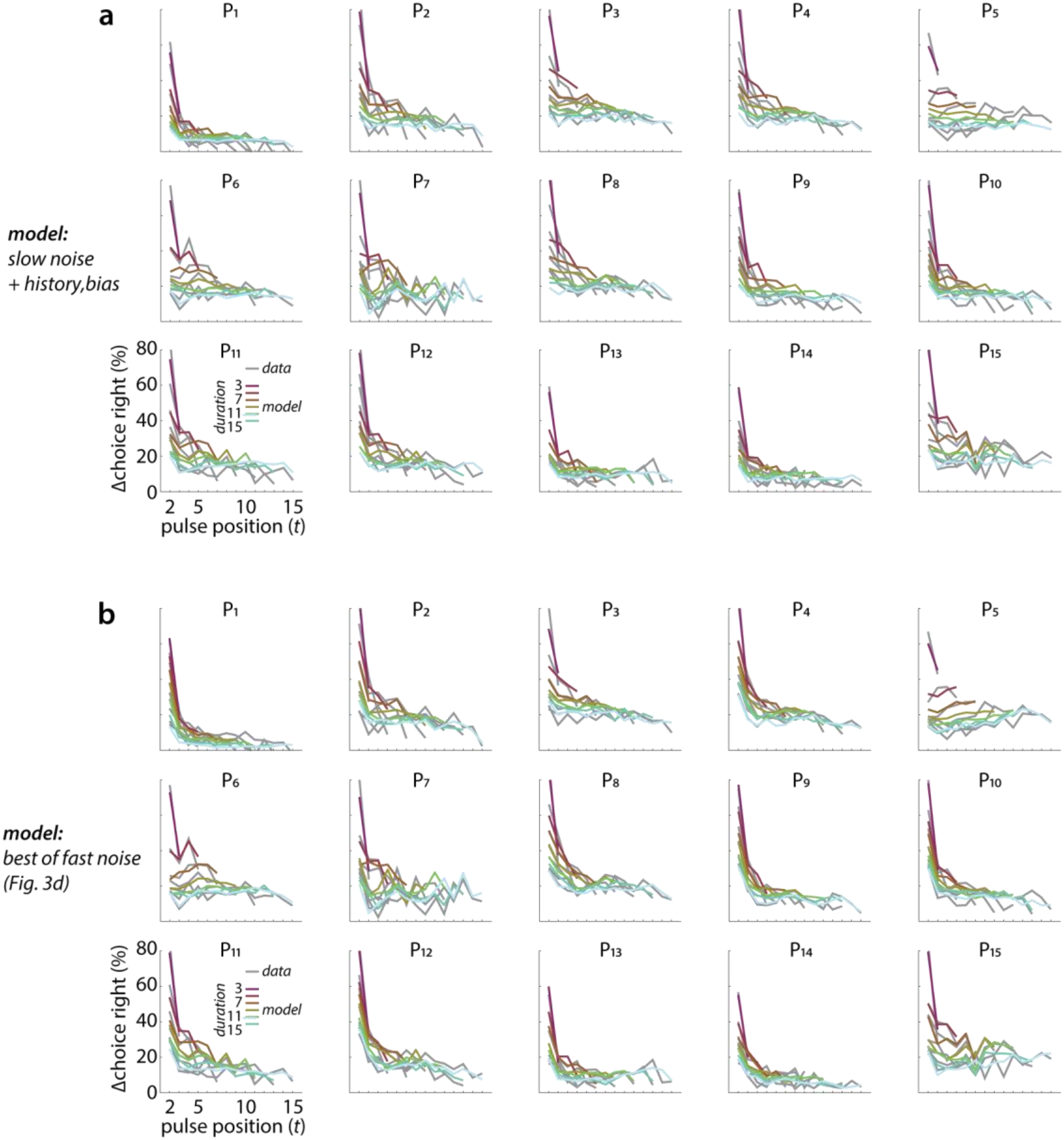
Predicted psychophysical kernels for all participants. **a**, Measured (gray) and predicted psychophysical kernels (same conventions as Fig. 3a) for all participants (panel title) for the slow noise model in Fig. 4e-h, top. **b**, Same as (**a**), but for the best fast noise model in Fig. 4e-h, bottom. The main qualitative features of the psychophysical kernels (gradually larger influence of early vs. late pulses for shorter sequences) are observed across all participants and are largely captured by both models.

**Supplementary Figure 7:**
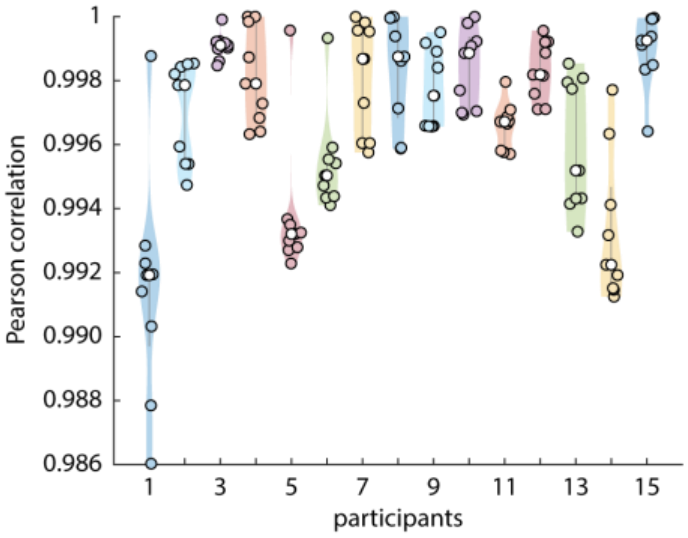
The best choice models result in highly correlated predictions. We compared the probability of a rightward choice predicted by the best fast noise model (Fig. 4e-h, bottom) and the 9 next best fast noise models (from Fig. 4d) across all sequences from a given participant (points: Pearson correlation between the corresponding predictions; white circles: median over models). Pearson correlation was appropriate to use here because a comparison between the probabilities of a rightward choice of the best fast noise model and the corresponding probabilities produced by the 9 next best fast noise models revealed an approximately linear relationship (not shown). The very large correlations imply that the best fast noise models predict almost identical probabilities of rightward choices across all sequences. Despite being endowed with somewhat different augmentation mechanisms, the fits of the best fast noise models for a given participant have thus converged to explain essentially the same structure in the data for that participant.

**Supplementary Figure 8:**
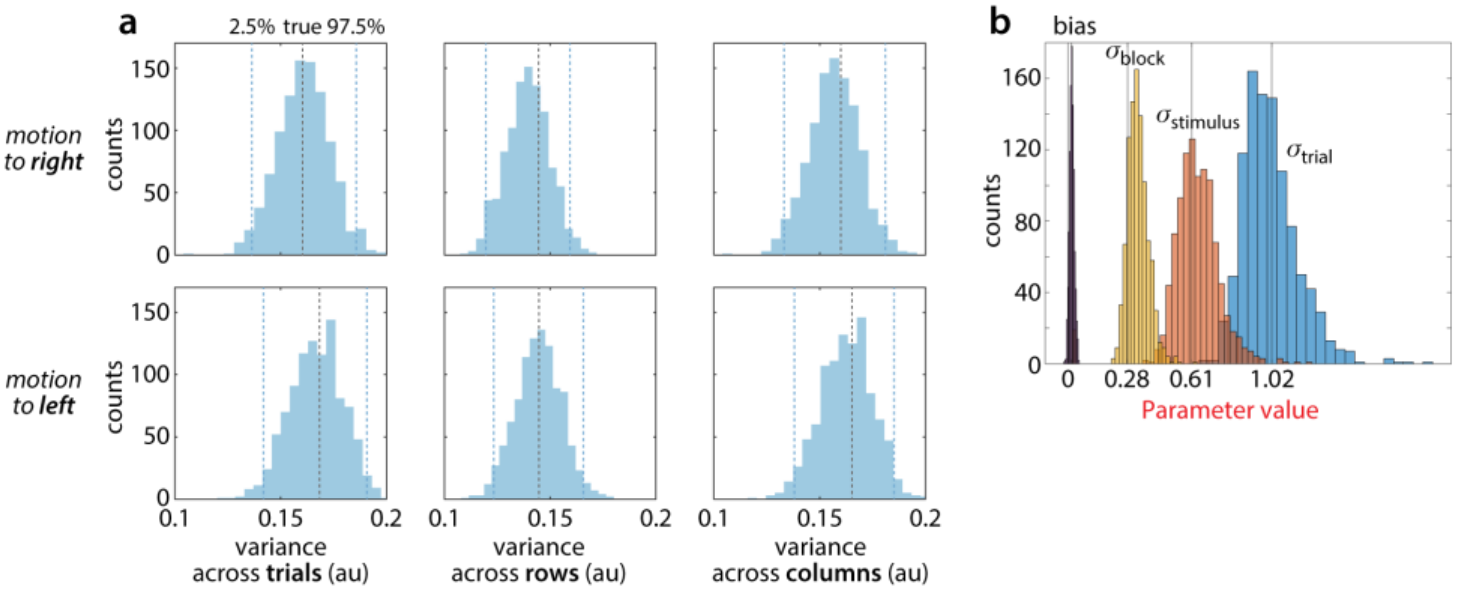
Validation of model fits distinguishing internal vs. external noise sources. To distinguish internal and external noise sources contributing to behavioral variability, we fit the data with probabilistic models generating choices. We evaluated the models in terms of their ability to explain the variance in choices across trials (single entries in the matrix in Fig. 6), the variance across blocks (variance of the within-column mean, Fig. 6a), and the variance across stimuli (variance of within-row mean, Fig. 6a). Here we show the fit to the example dataset from Fig. 6a. **a**, Measured (black dashed) and predicted variances for the model fit for the example dataset in Fig. 6a (histograms; blue dashed indicate 2.5 and 97.5 percentiles). We computed variances separately on sequences with right and leftward pulses (top and bottom) for 1000 simulated experiments. Simulations are based on a model receiving an input contaminated by various sources of noise: trial noise is drawn anew every time we show a stimulus; block noise is drawn once per block (120 stimuli in a block, presented in a randomized order) and kept fixed for all stimuli in a block; stimulus noise is drawn once per stimulus and kept fixed for every presentation of that stimulus. **b**, Validation of the fitting procedure on simulated ground truth data (1000 simulations). Grey lines show the ground truth values for bias, block noise standard deviation, stimulus noise standard deviation, and trial noise standard deviation (left to right). Each histogram shows 1000 values of the parameters found by the fitting procedure across simulations. The simulated choices are generated with probabilistic sampling and differ across simulations. As a result, the fitted parameter values differ across simulations, even for a fixed ground truth.

**Supplementary Figure 9:**
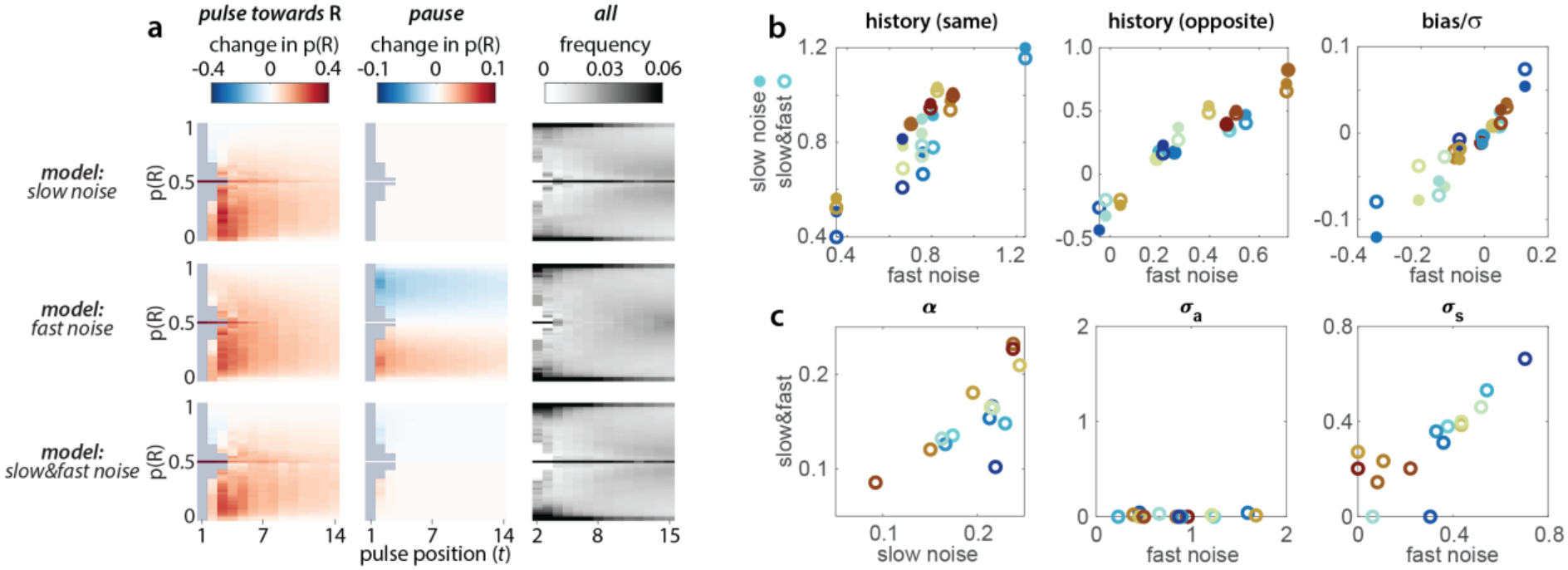
Comparison of models with slow noise, fast noise, or slow & fast noise. **a**, Dynamics of evidence accumulation in the model of slow noise (top; as in Fig. 4e-h, top), the best overall model of fast noise (middle; as in Fig. 4e-h, bottom), and a model analogous to the slow noise model but with the addition of fast sensory and memory noise (model 123+history&bias, Fig. 4b). As in Fig. 5c, we show the change in p(R) caused by a pulse to the right (left panel) or a pause (middle panel), conditional on pulse position in the sequence and p(R) before the pulse, as well as the histogram of p(R) values (right panel) as a function of pulse position, all averaged over sequences, pulse strengths, and participants. The three models produce similar, but not identical, histograms of p(R), and thus similar choices (see also Fig. 5d). However, the models with and without slow noise differ in their internal dynamics in particular after a pause (middle). **b**, Fitted history and bias parameters for the model of fast noise (x-axis) and the models of slow noise only or slow & fast noise (y-axis; filled or empty makers). For the history mechanism, we show the weight of a pulse following a pulse of the same or opposite direction, relative to that following a pause (as in Fig. 3c). The estimated history weights are consistent across models (left and middle). Likewise, the estimated bias term is highly consistent across models with or without fast noise (right). **c**, Left: fitted variance α of the slow noise for the model of slow noise and slow & fast noise. Both models retrieve large values of α. Middle and right: fitted variance σ_a_ and σ_s_ of the fast memory and fast sensory noise in the models of fast noise and of slow & fast noise. In some participants, the amplitude of the retrieved fast noise varies substantially across the two models.

## Methods

### Stimulus and experimental design

Participants were shown perceptual evidence in the form of a sequence of motion pulses. Each pulse had a prevalent direction of motion: rightward pulses contained stronger rightward compared to leftward motion, and vice-versa. The content of a sequence was defined using a probability sampling method (see below). This pulse-based stimulus design was inspired by an auditory paradigm in a landmark study (*56*). We adapted this design to the domains of motion discrimination. One advantage of motion over the original design based on sound clicks is that it allowed us to systematically control the strength of individual pulses (e.g Fig. 2a, right; motion strength).

At the end of each sequence, participants were asked to report whether they perceived more overall motion to the right or to the left in a two alternative forced choice task. From trial-to-trial, we varied both the strength of the motion pulses, as well as the structure of pulse sequences, to control task difficulty. All experiments were approved by the Cantonal Ethics Committee of Zurich.

### Creating motion pulses

To create motion pulses of different strength, we took advantage of a model of the receptive field properties of single neurons in primate visual area MT/V5 (*117, 118*). Performance in the random-dots motion discrimination task was shown to be causally related to the activity of directionally selective neuronal clusters in this area (*113, 114, 184*). The motion pulses are designed to elicit optimal responses in two subpopulations of pattern-direction selective neurons in area MT with opposing direction selectivity (*185*).

Each motion pulse is obtained by filtering 3-dimensional white noise (*118*), where two dimensions represent space, and the third dimension represents time. Filtering is implemented in the frequency domain, such that the retained components of the noise match the receptive field of a particular population of pattern-direction selective neurons in area MT (*117*). To this end, we employ “planar” filters in the Fourier space, whereby the orientation and slope of the plane determine the preferred direction and slope of corresponding neural population (Fig. S1). We refer to pulses obtained with a single filter, which evoke a strong motion percept, as having motion strength *k* = 1. To generate pulses resulting in a weaker motion percept, we superimpose two planar filters corresponding to two opposing directions of motion:

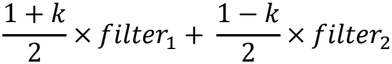

The correct direction of a pulse is determined by the dominant *filter*_1_. When both filters have equal weights (*k* = 0), the resulting pulse has no discernable dominant motion direction. By design, for *k* < 1 the pulses are not perceived as transparent motion in the two component directions, but as a single stimulus with weak or absent net motion. Each pulse lasted 129ms and amounted to one cycle of a periodic visual stimulus—two subsequent presentations of the same pulse resulted in a smooth percept, with no abrupt transition between the end of the first pulse and start of the first. This feature ensures that participants could not “count” discrete pulses in a sequence. The construction of the planer filters is discussed below.

We employed somewhat different motion strengths for different participants (P1, P14, P15: {0.1,0.2,0.4}; P2-P12: {0.2,0.4,0.8}; P13: {0.05,0.1,0.2,0.4}) in an attempt to achieve an average performance of approximately 70% correct answers during the first 2 blocks of task trials (not used for the analyses in the manuscript). We report data for the three largest motion strengths in each participant (*k*_1_, *k*_2_, *k*_3_; e.g. Fig. 2c).

### Creating pulse sequences

Each sequence consisted of *T* ∈ {3; 5; 7; 9; 11; 13; 15} slots (Fig. 1b), corresponding to stimuli lasting 0.39s, 0.65s, 0.91s, 1.16s, 1.42s, 1.68s, and 1.94s. We refer to the number of slots as the “duration” of a sequence (e.g. Fig. 2a). Each slot contains either a motion pulse (rightward or leftward motion) or a pause (static images), with smooth transitions between them. The first slot always contained a pause, to allow participants to adapt to a change of contrast before observing movement. All other slots were drawn according to the following rule: rightward and leftward pulses occur with equal probability *p* = 0.35, pauses with probability *p* = 0.3. Motion strength was fixed within a sequence. (Fig. 1b). Participants were asked to report the prevalent direction of motion in a sequence, i.e. the sign of true evidence (Fig. 1b). A single rightward pulse (a single white noise draw) and its mirror symmetric leftward pulse was used within a given sequence, to ensure smooth visual transitions between pulses (see above) and to allow us to distinguish internal and external contributions to choice variability (Fig. 6).

### Planar filter in Fourier space

The construction of the planar filter largely follows the approach described in (*118*). A planar filter is defined in Fourier space as a sum of 24 component filters, arranged to lie in a common plane and rotated by multiples of 7.5°. Component filters have an amplitude spectrum 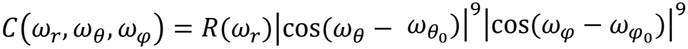 in spherical frequency coordinates, where frequency radius is given by 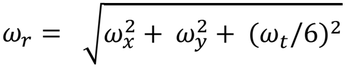 (*ω*_*x*_, *ω*_*y*_: cycles per degree; *ω*_*t*_ cycles per second). The elevation shift 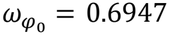 rad (39.8056°) corresponds to a 5 degrees/second translation downward. The radial frequency function *R* is a box function with smooth transitions from 0 to 1 given by ½ cycle of the cosine function. This function has a low cutoff at 0.4 cycles/degree and a high cutoff at 4 cycles/degree, and the overall spectral spread does not include values below 0.1 and above 5 cycles per degree. The typical widths of cosine transition regions are 0.29 cycles per degree (from 0.1 to 0.39) and 0.58 cycles per degree (from 4 to 4.58). 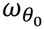 is set to achieve rightward and leftward motion instead of up and down translation. Each motion pulse consists of 11 frames at screen refresh rate of 85 Hz.

### Experiment setup and timing

Visual stimuli were presented on a CRT monitor (SONY CPD-G400, frame rate 85 Hz) in a darkened room, placed at a distance of 57cm from the participants. Stimuli were displayed in grayscale, using Matlab and the Psychophysics Toolbox extensions (*186*–*188*). Participants were instructed to maintain fixation on a small black dot in the center of the gray screen throughout each trial and to never directly look at the motion sequences. The visual stimuli (motion sequences) subtended 3° of visual angle were centered 3° of visual angle above the fixation point.

Stimuli were presented automatically with randomized timing. Events within a trial were separated by random delays, whose duration was given by adding draws from a truncated exponential distribution (specified by mean and maximum) to a minimum duration. Each trial began with the appearance of the fixation point. After a random delay (min: 0.3s; mean: 0.1s; max: 0.5s) the stimulus was presented. Stimulus offset was followed by a random delay (min: 0.3s; mean: 0.1s; max: 0.5s) at the end of which the fixation point disappeared, cueing the participants to report their choice by pressing the right or left arrow button on the keyboard (right or left choice, respectively). Participants had to respond within a response window of random duration (min: 1.7s; mean: 0.3s; max: 0.6s). Feedback was provided after a keypress or after the end of the response window, and was displayed for a random duration (min: 0.7; mean: 0.2s; max: 0.4s). A new trial started after a random inter-trial interval (min: 0.1s, mean: 0.04s; max: 0.2s).

Feedback was displayed in the center of the gray screen. For each correct choice, the symbols ‘:)’ were displayed in green. Incorrect answers were followed by the symbols ‘=(’ displayed in red. When no correct choice was possible (true evidence equal to 0), feedback was given randomly. If no choice was provided within the response window, we displayed the message ‘Unanswered’ in white and the trial was mixed back into the pool of upcoming trials.

### Participants and procedures—main experiment

We tested 15 participants (five male and ten female): 2 master students of neuroscience, 6 PhD students of neuroscience, 1 master student in another field of science, 1 PhD student in another field of science, 1 participant with a master’s degree in philosophy, 1 salesperson, 2 stay-at-home spouses, 1 high-school student. One participant (P13) is the first author of this paper. No participants other than P13 had any previous experience with our paradigm.

All the naïve participants were oblivious to the goals of the study, besides the instructions we provided before the beginning of the experiments. We instructed participants to report, with a binary choice at the end of each trial, whether they perceived more motion overall to the right or to the left. We told participants that it was important to maintain concentration and attention throughout the task and to perform as well as they could. We further instructed participants to not provide any choice at the end of a trial during which they felt distracted. Such trials were repeated later in random order.

Each of the participants participated in a training session consisting of two blocks of trials (~ 300 trials) in order to familiarize them with the paradigm, avoid confusion, provide any necessary clarifications, motivate them and ultimately ensure adequate and stable task performance. Those training sessions were not included in the final dataset; we used them only to establish performance baselines and to ensure that participants were following the instructions when left on their own. No participants had to be excluded from the study.

Participants were briefed about the meaning of the feedback they received after each choice, which they appeared to grasp intuitively. All participants showed emotional reaction to the feedback symbols: they were encouraged by positive feedback, wanted to avoid negative feedback, and made disgruntled noises when receiving negative feedback.

Trials were presented in blocks designed to last approximately 10 minutes. Each block consisted of 140 trials for participant P13 and 147 trials for the remaining participants. Participants worked at a comfortable pace, taking breaks to rest between the blocks, and usually took about one hour to complete 5 blocks. Participant P14 performed 12 one-hour sessions, while all the remaining participants performed 20 one-hour sessions. The total number of completed trials varied by participants (P1: 14994; P2-12 & P15: 14700; P13: 14000; P14 8820). Overall, we collected 214214 trials.

### Participants and procedures—internal vs. external noise (Fig. 6)

In a second experiment, we focused on distinguishing internal and external contributions to choice variability. Here we used just two possible sequences: [0 1 0] and [0 −1 0] (see Fig.1b, where 1 stands for a rightward pulse, −1 for a leftward pulse, and 0 for a pause). Importantly, analogous sequences also occurred in the main experiment. We chose one motion strength per participant individually with the goal to achieve an average performance of 80% correct choices, close to the performance level for the same type of sequences at the lowest motion strength in the main experiment (Fig. 2). The motion strength could be set either to 0.1, 0.15 or 0.2. The motion strength values of 0.1 and 0.2 were used also in the main experiment.

Each dataset consisted of 60 blocks of 120 trials, with 60 trials containing a pulse to the right and 60 a pulse to the left. The 60 leftward pulses were constructed as the mirror symmetric version of the 60 rightward pulses. Unlike for the main experiment, we only generated these stimuli once, during the first block. In every consecutive block, the same 120 sequences were shown again in a random order. Because each pulse is based on a random draw of white noise, different pulses can have differed amounts of filtered motion energy and thus result in motion percepts of somewhat different strength. This variability is reflected in consistent biases in the probability of a choice to right or left across different presentations of the same pulse (Fig. 6a). We model these stimulus-driven biases as “stimulus noise” in Fig. 6.

In this second experiment we collected 11 datasets, 7200 trials per dataset with a total of 79200 trials. That required 7 hours of data collection from each participant in addition to an initial introductory meeting. During this initial meeting the task was explained to participants and different motion strengths were tried out. The initial session was not included in the final dataset; we used them only to establish performance baselines and to ensure that participants were following the instructions when left on their own. No participants had to be excluded from the study.

We tested 9 participants (4 female and 5 male), all students of neuroscience: 3 PhD students of neuroinformatics, 1 master student in neurotechnology, 3 master students of neuroinformatics, 2 postdocs in neuroinformatics, one of them in neuromorphic computing. One participant (P13) is the first author of this paper. No participants other than P13 had any previous experience with our paradigm.

We collected one dataset per each participant, except P13, for whom we collected 3 datasets. These 3 datasets have numbers 3, 4, and 5 in Fig. 6c, where all datasets were ordered by the magnitude of the fitted variance of trial noise. The neighboring location of these three datasets along the x-axis implies that the fitted noise values are largely stable across multiple experiments in the same participant, although trial noise gradually decreased over subsequent experiments. Notably, the first of these three datasets differs from the other 10 datasets in this experiment in that we employed [0 1] sequences (instead of [0 1 0]) and we employed 120 unique stimuli within a block (instead of mirror symmetric right/left stimuli). Any additional experimental procedures and parameters not explicitly mentioned here were kept identical to those in the main experiment (described above).

### Psychophysical kernels and deviations from perfect accumulation

To determine how a pulse of evidence influences the final choice depending on the position of that evidence within our stimulus sequence we use psychophysical kernels (*131*–*134*). To compute the kernel “weight” at the *i*-th position, we compute the difference in the percentage of rightward choices between all the trials that have an R pulse vs an L pulse in the *i*-th position within a sequence.

An optimal behavior in this paradigm (if we define optimal by highest achievable performance, disregarding any costs) is to take every piece of evidence into account and to weigh all pieces equally. Such a solution is known as perfect integration of evidence (*189, 190*). Given that the same evidence is presented on average at each of the available positions within a trial sequence, a perfect integrator produces a flat psychophysical kernel (Fig. 3d,f).

A wide variety of psychophysical kernels have been reported in the literature depending on the task and species of participants. Flat psychophysical kernels and optimal evidence accumulation were found for rats and humans in some studies (*56, 191, 192*), but not for mice (*191*). Other studies observe monotonic decrease in psychophysical kernels (*68, 193*–*195*), as well as increase (*196*), and non-monotonic temporal weighting for 3-second stimuli (*197*), but not for stimuli lasting 1 or 2 seconds. For comparison, our longest stimuli take 1.94 sec, but given the variability of the findings we did not have any prior expectation for the outcome of this analysis.

The estimated psychophysical kernels (Figs. 3,4) imply that participants assign different weights to evidence shown at different times within a stimulus (*198*). Across all participants, we find that the weight of early vs. late pulses gradually increases for shorter sequences. The finding that early pulses are weighed more than late ones is referred to as *primacy*, whereas a larger weight of late vs. early pulses is referred to as *recency* (as observed in some of our participants for the longest sequences).

Similar time-dependent kernels have been described in the past and have led to many different, often inconsistent, mechanistic implementations. Both primacy and recency, as well as transitions between the two, have been previously reported in the literature and interpreted as support for different deviations from perfect accumulation of evidence (*68, 126*). While some studies found support for bounded evidence accumulation (*67, 85, 103, 109*) and against models with leakiness or instability (*68*), other studies have argued in favor of a leaky accumulator (*55, 122*–*126*). Brunton et al implemented both a boundary *B* and a leakiness or instability parameter λ, and reported that the best fit resulted in a very high, “ineffective” bound (*B* → ∞) that was never reached (*56*). In our paradigm, we even observe non-monotonic evidence weighting for some participants and stimulus durations. Past work explained such non-monotonic weighting as resulting from a time-dependent leak term (*197*). Other mechanism like sensory adaptation (*56*) or “urgency” signals arising in settings when participants respond to time pressure or try not to get distracted by irrelevant information (*199, 200*) may lead to further time-dependency in the psychophysical kernels.

Given the contradicting conclusions of past studies, we augmented models of perfect evidence accumulation with most of the above mechanisms, in all possible combinations. As described in detail below, we considered four “augmentation mechanisms”, whose parameters were allowed to be time-dependent within a trial: a time-dependent boundary *B*_*t*_; a time-dependent leak/instability *L*_*t*_; a time-dependent sensory gain *G*_*t*_, which could mimic effects of attention-like mechanisms (*199, 200*); and a “history” mechanism, which allows serial dependencies between pulses as they could occur due to sensory adaptation (*56*) or unequal weighing of pulses based on their information content (*201*).

### Models

To assess quantitatively whether Weber’s law applies to our data (Fig. 2) and to infer the mechanisms of accumulation of evidence underlying Weber’s law (Fig. 4) we fitted several related models to the participant’s choices. Below, we first present a general formulation of a model of evidence accumulation that is based on a stochastic differential equation incorporating all the augmentation mechanisms discussed above. We then discuss several special cases of this general model that are used in the manuscript, namely: models of fixed, low complexity (i.e. few parameters) that incorporate both slow and fast noise (“Models with slow and fast noise”, Fig. 4b,c; see also Fig. S9); a large family of models of varying complexity that incorporate only fast noise (“Fast noise model family”, Fig. 4d); the simplest model incorporating only slow noise that explains all key features of the data (“Minimal slow noise model”, Fig. 4e-h, top); and descriptive models where the stochastic process is approximated by a logistic function, which we use to infer the main determinants of performance (“Descriptive models”, Fig. 2).

### A general stochastic model of evidence accumulation

We formulate a family of models to include both slow and fast noise and four augmentation mechanisms previously proposed in the literature. The equation determines the temporal evolution of a decision variable (an “accumulator”) *a*:

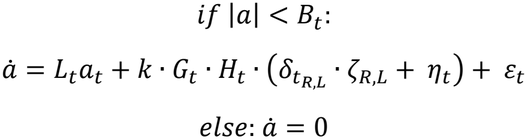

where we use 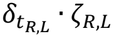 as a short notation for 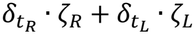.

Here 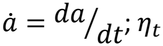 is the i.i.d. Gaussian variable drawn from 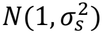 with every pulse, representing **fast sensory noise** 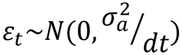 is drawn for every time step, representing **fast memory noise**; 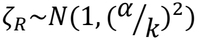 and 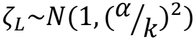 are drawn once per trial, and represent **slow sensory noise** for right and left pulses respectively; 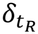 and 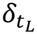 are delta functions (centered on the times *t*_*R*_ and *t*_*L*_ of right and left pulses) that separate the evidence by pulse direction; *B*_*t*_ is the time-dependent height of the sticky decision boundary; *G*_*t*_ parameterizes the mean time-dependent gain from a sensory pulse; *L*_*t*_ parameterizes a time-dependent leak or instability in the decision variable *a*; *k* is the motion strength of a pulse, which is fixed within a sequence; 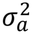 is a diffusion constant, parameterizing the magnitude of fast memory noise in *a*; 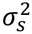 parameterizes the magnitude of fast sensory noise; and *α*^2^ parametrizes the magnitude of slow noise.

Choices are generated from *a* by considering the bias term *b*. A leftward choice is generated when *a* ≤ *b*, and a rightward choice otherwise. The subsection on the minimal slow noise model provides an example of how the bias is used in analytical solutions to translate the distribution of the accumulator variable *a* into the probability of choice.

### Models with slow and fast noise

To compare how well slow and fast noise can explain the data (Fig. 4b,c), we considered models of low complexity that lacked most of the augmentation mechanisms (only the history mechanism was used, motivated by the findings from the descriptive models, Fig. 3b). Specifically, we set *G*_*t*_ = 1, *L*_*t*_ = 0, and *B*_*t*_ → ∞. The effect of previous pulse history on the current pulse was given by:

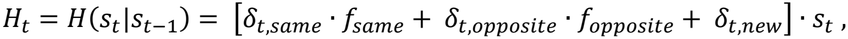

Where *s*_*t*_ provides the identity of the current pulse, taking values of 1 for rightward pulses, −1 for leftward pulses, 0 for a pause; δ_*t,same*_, δ_*t,opposite*_, δ_*t,new*_ are delta functions at the times when a pulse was preceded by a pulse in the same or opposite directions, or by a pause (new; a static slot) respectively; *f*_*same*_, *f*_*opposite*_ parameterize evidence weighting depending on the history of a previous pulse. This mechanism changes the weight of the pulse at time *t* based on the pulse at time *t*−1 (same direction, opposite direction, or static). A more general (time-dependent) formulation of the history mechanisms is discussed in the next section.

### Fast noise model family (Fig.4)

To evaluate whether models that lack slow noise, but include various augmentation mechanisms, can explain the data, we tested a large family of models of varying complexity (*202*). In the absence of slow noise, the general formulation of the stochastic accumulation model reduces to:

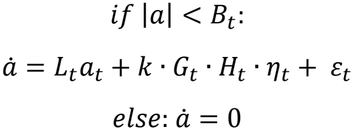

Here we employ the most general formulation of the history mechanism:

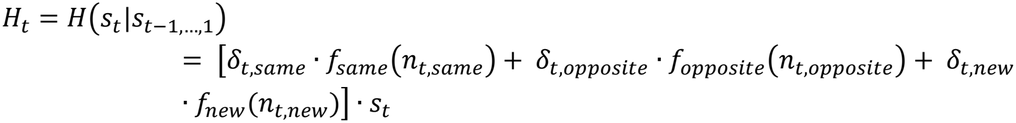

where δ_*t,same*_, δ_*t,opposite*_, δ_*t,new*_ are delta functions at the times when a pulse was preceded by a pulse in the same or opposite directions, or by a pause (new). To allow the augmentation mechanisms to be time-dependent within a trial, *f*_*same*_, *f*_*opposite*_, *f*_*new*_, *L*_*t*_, *G*_*t*_, *B*_*t*_ are polynomial functions. *f* parameterizes evidence weighting depending on the history of preceding pulses; *n*_*t,same*_, *n*_*t,opposite*_, *n*_*t,new*_ are the number of the preceding consecutive ‘same’ and ‘opposite’ pulses, including the current one, or the number of pauses before a ‘new’ pulse. In Fig. 3d *f*_*same*_, *f*_*opposite*_, *f*_*new*_ are listed as *history*_1_, *history*_2_, and *history*_3_ respectively. In cases where *f*_*new*_ is a constant value (a polynomial of order 0), during model fitting we set *f*_*new*_ = 1 to avoid redundancies in the parameters and sloppiness during model fitting. When *f*_*same*_, *f*_*opposite*_, *f*_*new*_ are all constant, the above formulation of the history mechanism reduces to the simpler definition used in the previous section.

If model complexity (number of parameters) is not bounded, the above equations describe an infinite number of distinct models. A particular representative of the model family is defined by two factors: the particular combination of the four augmentation mechanisms *B*_*t*_, *G*_*t*_, *L*_*t*_, and *H*_*t*_ (between 1 and 4 mechanisms are included in a given model) and the number of parameters associated with each augmentation mechanism. When more parameters are associated with a given mechanism, that mechanisms can express a richer time dependence: 1 parameter implements a constant (as in the core model), 2 parameters a line, 3 a quadradic function, and so on. Concretely, we represent these time-dependent functions as a sum of orthogonal Legendre polynomials (see Computational methods below).

To explore the resulting model space, we employed a combinatorial approach. First, we set the total number of parameters assigned to the augmentation mechanisms, from 1 to 8. Second, we considered all possible ways to distribute the total number of parameters across augmentation mechanisms. For example, 3 parameters could be distributed across three mechanisms, meaning that all three would be described a by constant (no time-dependence); across two mechanisms, meaning that one would be constant, whereas the other would have a linear time-dependence; or across one mechanism, which would have a quadratic time-dependence. We defined the model family resulting from all ways to distribute the parameters in a combinatorial fashion. We also added to this family selected models with 9-11 total parameters assigned to the augmentation mechanism, to explore promising regions of model space.

The total number of parameters in a given model is obtained as the sum of all parameters assigned to the augmentation mechanisms and all additional parameters. For the fast noise model family, the additional parameters are the bias term and the variance of the fast memory and fast sensory noise.

### Minimal slow noise model (Fig.4)

The minimal model that can explain all key features of the data only has slow noise and the simplest version of the history mechanism:

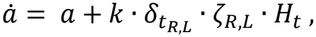

where the history mechanism *H*_*t*_ = *H*(*s*_*t*_|*s*_*t*−1_) requires two parameters and is defined as in “Models of slow and fast noise” above. In total, this model has four parameters: two for history, the bias *b*, and α parameterizing the slow noise.

For a fixed draw of slow noise, this expression for the minimal slow noise model is analogous to the equations of a classic drift-diffusion model (*34, 35, 82*), albeit with vanishing fast noise.

The minimalistic slow noise model can also be expressed in a formulation analogous to a linear-ballistic accumulator (*88, 143*). To this end, we first interpret the above expression as reflecting accumulation along two competing accumulators. When a rightward pulse happens, we update the first accumulator by Δ_*R*_= *k* + *u*_*R*_, where *u*_*R*_ is drawn from *N*(0, *α*^2^) once per trial. When a leftward pulse happens, we update the second accumulator by *Δ*_*L*_= *k* + *u*_*L*_, where *u*_*L*_ is drawn from *N*(0, *α*^2^) once per trial. By the end of the trial the total accumulated evidence towards rightward (or leftward) choice then becomes *a*_*R,L*_ = Δ_*R,L*_ · *N*_*R,L*_, which is a continuous random variable drawn from Gaussian distribution *a*_*R,L*_~*N*(*k* · *N*_*R,L*_, (α · *N*_*R,L*_)^2^). The accumulator with the higher value wins, which is equivalent to the choice being determined by the sign of *a*_*R*_ − *a*_*L*_, which is a Gaussian variable as well. The probability of rightward choice is then given by the mass of the distribution above the bias level: 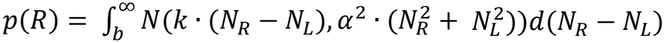, where *b* is a bias term.

We can then show that for a given value of accumulated relative evidence 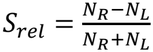 the distribution of *a*_*R*_ − *a*_*L*_ has a constant coefficient of variation (CV), a measure that has been used to assess whether a particular judgement adheres to Weber’s law (*38, 203*). The coefficient of variation is a relation of standard deviation to mean, so in our slow noise process it takes the form of

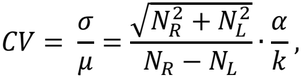

where α, the standard deviation of the slow noise, and *k*, the motion strength of the pulse, are both constants. For any given *S*_*rel*_ = *f*, where 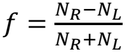 is a constant, we can express:

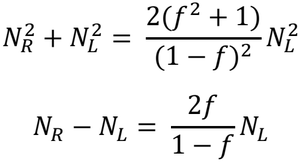

And thus:

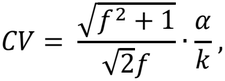

which makes the coefficient of variation a constant for any given value of *S*_*rel*_. Thus, the behavior of this model follows Weber’s law and resembles the simpler descriptive model combining the accumulation of relative evidence with a logistic choice function, considered in the following section.

### Descriptive models (Fig. 2 & Fig. 3)

To infer what features of the stimuli determined behavior, and to validate Weber’s law in the data, we fit the participants’ data with several descriptive models that are closely related to the mechanistic, stochastic models introduced above. We considered both models implementing perfect integration of evidence (true or relative), as well as models implementing augmentation mechanisms analogous to those discussed above. The models of perfect integration (Fig. 2d-i, Fig. 3d,f), as well as models in Fig. 3b,e-g, deviating from perfect integration, use the logistic function 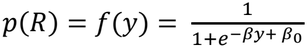 to transform the evidence *y* accumulated within a trial into the probability *p*(*R*) of rightward choice. Two parameters *β* and *β*_0_ specify the slope and the bias respectively and are fitted for each participant.

We employed two types of evidence for these descriptive models: weighted true evidence and weighted relative evidence. For weighted true evidence, the input to the logistic function takes the form *y* = *k* · *S*_*true*_, where *k* stands for the motion strength of a pulse, 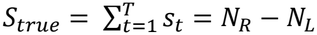 is the true evidence, *s*_*t*_ is the momentary evidence, *T* is the sequence duration, and *N*_*R,L*_ is the total number of rightward or leftward pulses within the trial sequence. For weighted relative evidence, the input takes the form *y* = *k* · *S*_*rel*_, where 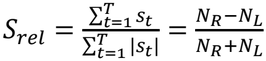 is the relative evidence.

Adding time-dependent mechanisms to these descriptive models (Fig. 3b,c,e,g) can be viewed as simply tracking the mean of the stochastic models:

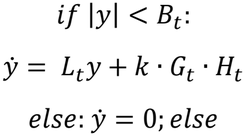

with 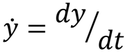 and other terms defined as before. To account for the influence of noise, the final value of *y* is transformed into the probability of rightward choice with the logistic choice function. For models based on true evidence, the history mechanism is defined as:

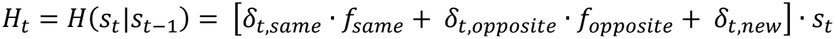

Whereas for models based on relative evidence it is:

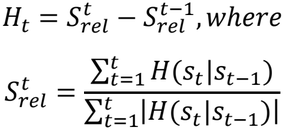

When adding augmentation mechanisms to the descriptive models, we aimed to achieve a fair comparison between all mechanisms in isolation. We thus assigned 2 parameters to each augmentation mechanism, i.e. the minimum number of parameters required for the history mechanism. Concretely, *B*_*t*_ and *L*_*t*_ are both represented as a sum of orthogonal polynomials up to order 1. On the other hand, *G*_*t*_ is represented as a sum of orthogonal polynomials of orders 1 and 2; order 0 is omitted for gain because, as a constant, it multiplies both the numerator and denominator in *S*_*rel*_ and thus cancels out. We also explored all pairwise combinations of the three best performing mechanisms for this family of descriptive models. Descriptive models without augmentation mechanisms had 2 parameters for the choice function. Descriptive models with one or two augmentation mechanisms had 4 or 6 parameters, respectively.

### Dynamics of evidence accumulation (Fig. 5 and Fig. S9)

Comparing the dynamics of models relying on different augmentation mechanisms and noise sources is challenging, as models producing qualitatively very different trajectories of the decision variable can nonetheless result in similar choices (Fig. 5a,b). We addressed this challenge by constructing three representations of the dynamics that abstracts the underlying single-trial trajectories of the decision-variable, by considering only how the probability of a particular choice evolves over time within a sequence. These representations are designed to capture the model dynamics “averaged” over all sequences shown in an experiment. As a first step, we estimated the average distribution of values for the probability of a rightward choice, p(R), at each time within a sequence (from slot 1 to 15). To this end, we bin the values of p(R) and compute a histogram at each possible time in a trial (“histogram” plot; Fig. 5d; Fig. S9a, right). As a second step, for each time t, we computed the average change in p(R) between t and t+1, conditional on the value of p(R) a time time t. We computed this change Δp(R) separately for sequences that at t+1 contained a rightward pulse or a pause, to reveal dynamics that primarily reveal input-related (“pulse” dynamics; Fig. 5c, left; Fig. S9a, left) and internal dynamics (“pause” dynamics; Fig. 5c, right; Fig. S9a, middle). We computed similar representations for the probability of left-ward choices p(L), whereby the “pulse” dynamics was expressed conditional on the presentation of a left-ward pulses. We then averaged the corresponding representations based on p(R) and p(L), after an appropriate transformation (see “Computational methods” below).

### Computational methods

#### Variance propagation

For models without sticky boundaries, variance accumulation is approximated as a sum over small increments *dt*. We take those increments to be the length of one pulse divided by *τ* = 100, which amounts to 1.3 ms. The value of discretization *τ* was validated by comparisons with analytical solutions for a simple 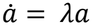 model. Fast noise is sampled with each time increment, while slow noise is sampled only once per trial.

At each time-step, the distribution of the decision variable *a* is described by a normal distribution. The evolution of its mean is described above, in the subsection on Descriptive models. If at timestep *t* − 1 the variance of the fast memory noise, fast sensory noise, and slow sensory noise have values *v*_*memory,t*−1_, *v*_*sensory,t*−1_, and *v*_*slow,t*−1_ respectively, then their variances at timestep *t* are expressed as

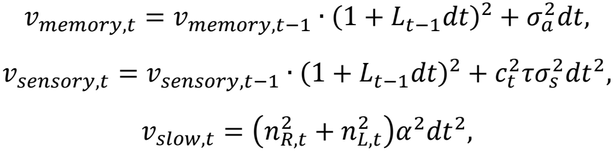

where 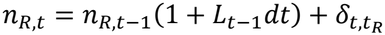 and 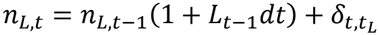 represent modified pulse counts towards right and left respectively; *c*_*t*_ = *kG*_*t*_ · *H*(*s*_*t*_|*s*_*t*−1,…,1_) is the input; and the other parameters as above.

### Orthogonal polynomials

When fitting complex multiparameter models it is important to avoid model sloppiness (*204*). Parameters of sloppy models can vary over wide ranges without much change in the output of the model and in fit quality. One major source of sloppiness comes from having groups of parameters whose effects can be traded for one another. For example, on an interval [0, 1] the coefficient before a monomial *x*^4^ can be traded for a combination of coefficients before *x*^3^ and *x*^5^, since all those monomials have similar smooth increasing behavior on that interval.

To avoid such redundancy, we expressed the time-dependence of augmentation mechanisms with orthogonal polynomials designed such that each polynomial has a different shape on the region of interest, which in our case is the stimulus length. Specifically, we used the shifted Legendre polynomials, which by construction cannot be traded for one another. We choose polynomials instead of splines as both approaches appear equivalent from a statistical point of view, but splines also require the definition of split points or subintervals for polynomial pieces, which we have no principled way of choosing a priori.

The Legendre polynomials up to order *n* = 7 (the highest order we use) are:

| n | Orthogonal polynomials P<sub>n</sub>(x) |
|---|---|
| 0 | 1 |
| 1 | x |
| 2 | $\frac{1}{2}(3x^{2} - 1)$ |
| 3 | $\frac{1}{2}(5x^{3} - 3x)$ |
| 4 | $\frac{1}{8}(35x^{4} - 30x^{2} + 3)$ |
| 5 | $\frac{1}{8}(63x^{5} - 70x^{3} + 15x)$ |
| 6 | $\frac{1}{16}(231x^{6} - 315x^{4} + 105x^{2} - 5)$ |
| 7 | $\frac{1}{16}(429x^{7} - 693x^{5} + 315x^{3} - 35x)$ |

Originally the polynomials are defined as an orthogonal system over the interval [−1,1]. However, we needed them to be orthogonal on the time-interval spanning the longest possible accumulation duration across all employed sequences. Our maximum stimulus duration is 15 pulses, but the first pulse is always a pause. To achieve orthogonality over the entire duration of the last 14 pulses of the longest sequences, we employed an affine transformation from [−1,1] to [*m, n*], of the general form:

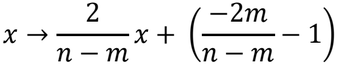

In our case [*m, n*] = [0,13 · *dt*], and thus the transformation simplifies 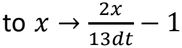, where *dt* = 11/85 is the length of a pulse. We use the shorter timeline of [0, 12 · *dt*] for ‘same’ and ‘opposite’ history effect mechanisms, since any moving pulse in the second time-bin can only be ‘new’, i.e. preceded by a pause at the beginning of our stimulus. We thus used the transformation 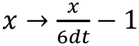.

#### Parameter fits

A model mathematically related to the Ornstein-Uhlenbeck formulation of (*56*) has been proven to have a concave log-likelihood (*205*). While our stochastic models are closely related to those models, we do not necessarily expect all of our models (263 fast noise models, 16 descriptive models, and 22 models of slow and fast noise) to be similarly concave, as we added a time-dependency for the augmentation mechanisms. For this reason, when fitting participants’ data we used a large number of randomly chosen starting points (N=204) for each model, to increase the chances of finding a global maximum of the log-likelihood. All model fits were performed with the `fminunc` Matlab function.

As a cost function we provide the probability of observing the data given the model for any particular set of fitted parameter values 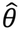 considered for model *M* (i.e., the likelihood). Let *D* represent participant’s choices across all trials, i.e., the observed data. Then, assuming that trials are independent, the likelihood of the data given the model can be computed as

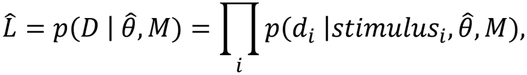

where *d*_*i*_ is the choice participant made on a trial *i* after observing evidence in the motion pulse sequence of *stimulus*_*i*_. For models without a boundary the probability to choose right is computed as the cumulative distribution mass above the bias, where mean, variance and bias are known, while for models with a sticky boundary it would be the fraction of at least 1000 simulated runs of the respective model that terminated above the bias.

The best fit parameters 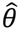 maximize the likelihood of observing the participant’s choices under the model *M*. For computational reasons, the cost function is provided in the form of negative log likelihood and the algorithm searches to minimize its value:

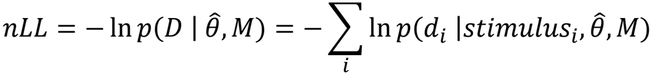

### Quantitative model comparison

As measure of model performance, we performed a 2-fold cross-validation and computed the cross-validated negative log-likelihood (nLLcv). The lower the score, the better the model is able to explain the data, at least quantitatively. This procedure allows models with different number of parameters to be compared on equal footing: the holdout likelihood score is not inflated by the number of parameters in the model since no parameters are fit to the test, i.e., holdout, dataset. We balanced the test and train datasets in terms of the number of trials, motion strengths, stimulus durations and trial production times. This 2-fold cross-validation was possible, while retaining sufficient data to fit also models with large numbers of parameters, thanks to the large number of trials per participant (14700 trials in most participants). Our choice to train models on only half of the dataset instead of leaving out e.g. one tenth of collected trials (for a 10-fold cross-validation) was motivated by a consideration of the required time and computational resources. Due to the large number of tested models and initial conditions per model, fitting all models for a given participant took approximately 120 hours of computations on 150 CPU cores.

Since we computed somewhat different numbers of trials per participant, we generally compared models and participants with the negative log-likelihood per trial. The exception is Figure 4d, were we multiplied the negative log-likelihood per trial by 14700 trials for all participants.

### Dynamics of evidence accumulation

To generate representations that capture the input-related and internal dynamics of the models (Fig. 5c,d; Fig. S9a), we first created a set of 2430 unique input sequences of duration 15 (the longest duration used in the experiments) and considered each sequence at a number of different motion strengths. The range of motion strengths matched that used in the experiments, but unlike in the experiments, here we used a much larger number of motion strengths within this range, namely 40 logarithmically spaced values. In total, the dataset thus included 2430×40 = 97200 sequences. For any given sequence in the set, we ensured that also the “symmetric” sequence was included, i.e. the sequence for each left pulse is replaced by a right pulse and vice-versa.

We simulated stochastic models on this dataset based on the parameters of the best fit on the data of a particular participant. One exception was the bias parameter, which here we set to zero for all simulations, irrespective of the bias value retrieved by the individual fits. We excluded the bias for two reasons. First, it allowed us to combine the effects of the left and right pulses into a single plot, by simply “flipping” the resulting Δp(L) plots along their vertical axis and then averaging them with the corresponding Δp(R) plots. Second, it allowed us to emphasize differences in the dynamics across participants that would otherwise have been partially obscured by differences in the respective choices biases.

The model simulations produced a time-dependent p(R) for each sequence. To compute the histogram of p(R) values across all sequences, we binned the range from −1 to 1 in 51 bins. For illustration purposes, we duplicated the bins corresponding to p(R)=1 and p(R)=-1 in all histogram plots, as much of the mass of the distribution at each time t can be contained within these bins but is otherwise difficult to see. To compute the pulse and pause dynamics, we considered each sequence that contributed to a particular p(R) bin at time t; computed p(R) at time t+1, conditional on whether the slot at t+1 was a right pulse or a pause; and retained the difference Δp(R) between the values at t+1 and t.

### Modeling internal vs. external noise (Fig. 6)

We use an approximate, fast method to quantify the relative strength of the three different types of noise, i.e. the ratios between *σ*_*t*_, *σ*_*s*_, and *σ*_*b*_, the standard deviations of the trial noise, stimulus noise, and block noise respectively. As we are only interested in the ratios, we start by fixing *σ*_*t*_ = 1. Using the variance of the Bernoulli distribution *p*(*p* − 1), we get an expected value of

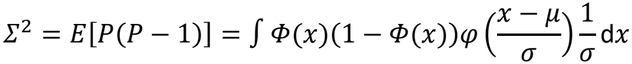

for the variance within a single stimulus, across blocks 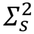 by substituting

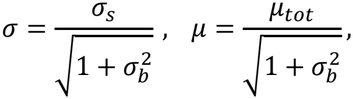

where *μ*_*tot*_ is the total bias, *φ* and *Φ* the PDF and CDF of the normal distribution respectively. Conversely, we get the expected value for the variance across stimuli, within a single block 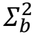 by substituting

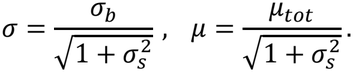

For the expected value of the outcome of the Bernoulli trial itself across all trials *p*, we have

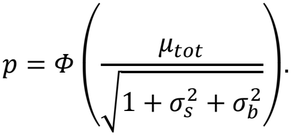

Using the above quantities of expected within stimulus variance 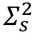, expected within block variance 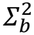, and expected value across all trials *p*, we can use numerical optimization to fit their respective sample statistics, which are the sample variances 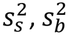, and the sample mean 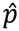, respectively:

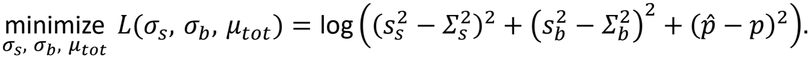

For fast integration, we use the Riemann sum ∫ *f*(*x*)d*x* ≈ *Σ*_*i*_*f*(*x*_*i*_)d*x* with 10^4^ evenly spaced points in [−20,20]. For numerical optimization, we use MATLAB’s `fmincon`.

## Figures: Additional Information

***Figure 1***

Each stimulus has dimensions *ω*_*x*_ × *ω*_*y*_ × *ω*_*t*_ of 104 × 104 × 121. (a) plot is for stimulus(:,:,1). (b) plots are for stimulus(52,:,:).

***Figure 2***

a. We use the trials with 0 < |*S*_*true*_| < 7 (the absolute net motion direction higher than 0 and lower than 7). For trials with zero net true evidence there is no correct answer, and thus by definition performance is at chance level. We omitted from the plot trials with net true evidence higher than 7 (which means that we showed 7 more pulses in one direction of movement than to the other), as the low number of such trials resulted in very imprecise estimates. (b, left) As in (a), we use the trials with 0 < |*S*_*true*_| < 7. Each bin has a minimum of 30 trials. We compute the standard error of the mean for all bins, but only plot only bins with the 75% smallest errors across all bins. The 25% excluded bins have the lowest amount of data and highest level of uncertainty about their estimates of performance. (b, right) As in (a), we use the trials with 0 < |*S*_*true*_| < 7. Each bin has a minimum of 200 trials. We again compute the standard error of the mean for all bins, but only plot only bins with the 75% smallest errors across all bins.

***Figure 3***

(b) Each augmentation mechanism has 2 parameters and can fit a constant or time-dependent linear boundary, a linear or quadratic gain, a constant or linear leak/instability. Unlike the other mechanisms, the history mechanism depends not on global time (# of pulses since the start of the sequence), but solely on the identity of the previous pulse. We also show combinations of augmentation mechanisms (4 parameters), but they do not improve the fit notably.

***Figure 4***

(a) We show sequence [0 1 0 0 1 1 0 1 1]; motion strength k=0.8, each noise variance = 1. Slot length 11/85, as in actual stimuli. Here we do not show the additional temporal discretization used in the model simulations. For illustration purposes, here we set slow noise and memory noise to only have positive values, by taking the absolute values of the actual noise draws.
(c) We report Kendall’s tau because of a nonlinear relationship between the new (when one noise value set to zero) and original probabilities for the model to make the same choices as participants. As we have a large sample of data, Kendall’s tau is expected to surpass Spearman’s rho in reliability. Importantly, we compare the probabilities to make the same choice as a participant did, because those probabilities underlie the nLL cost-function that we chose as our goodness of fit measure for cross-validation (CV-dataset, which the models were not fitted to). Kendall’s tau was computed using the Matlab function `corr`.
(d) nLLcv is first computed per trial and then multiplied by 14700 (the amount of trials that we have for most of our participants). Throughout the paper individual participants are always coloured in the same way: from best (red) to worst (blue) ordered by ΔnLLcv, i.e. cross-validated negative log-likelihood of the slow noise model relative to the best fast noise model in **d** per participant. For 8 participants slow noise model has the lowest (best) score, those points overlap at 0.

***Figure 5***

(a) Simulated time-course of accumulated evidence (normalized by the maximum of 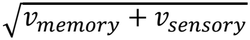 for the best fast noise model and by the maximum of 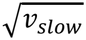 for the slow noise model; see above). Motion strength k = 0.4.
(b) 21 bins were used to plot the probability density with `imagesc`. To best reveal the structure in these images, we normalize each probability density value by the maximum value at that time-step.

***Figure 7***

The model used to generate all plots had three parameters: [slow noise, fast memory noise, fast sensory noise] with variances set to (left) [0.0192, 0.0040, 0.1037]; (middle) [0.0192, 0.0012, 0.0311]; (right) [0.0192, 0, 0]. Stimulus is a continuous stream of 1*k in pulses (1 to 9), where k ∈ {0.1, 0.2, 0.4, 0.8} motion strength.

***Figure S2***

(a) We bin relative evidence and excluded trials with vanishing net motion direction. Each bin has a minimum of 30 trials. We compute the standard error of the mean and plot only bins with errors below the 75-th percentile of the distribution of those errors.
(b) Here we replot the same datapoints as in Fig. 3b for perfect accumulation of true evidence (on x-axis) and relative evidence (on y-axis), one point per participant. As in the remainder of the figures, colors for participants are matched to Fig. 4 of the main paper.
c) The right and left plots present the same data, though colored differently. As in the remainder of the figures, colors for participants are matched to Fig. 4 of the main paper. For each participant and stimulus motion strength separately we test the null hypotheses *H*0: *p*_1_ = *p*_2_ against the alternative *H*1: *p*_1_ ≠ *p*_2_, where *p*_1_ is performance (probability correct) for all no-swtich trials that provided 1 motion pulse (absolute motion direction = 1) and *p*_2_ is performance (probability correct) for all no-swtich trials that provided 2 motion pulses (absolute motion direction = 2). We only consider stimuli of duration 3, because we have the most data points for such stimuli. We calculate the test statistic

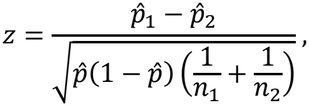

where 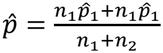
We compare test statistic to the critical region value corresponding to 99% confidence level. For a two tailed test if |*z*| > *z*_α/2_ we can reject the null hypothesis, otherwise we fail to reject it. We also performed the one-tailed test with alternative hypothesis p2>p1, then the lower tail *z* < *z*_*α*_; in both cases the resulting plots are same.

***Figure S4***

In panel **c** the *average σ*_*s*_ is computed as average gain multiplied by the standard deviation of sensory noise:

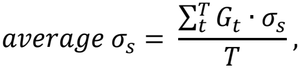

where T = 14, as the maximum duration of our sequences is 15 pulses and the 1^st^ pulse is always a pause, so it would not constrain the fit of G (see more in section Orthogonal polynomials above).

***Figure S7***

We chose the 10 best models by nLLcv, but using other metrics to sort the models by goodness of fit (BIC, cross-validated BIC, nLL, cross-validated nLL) gave similar results. Colour shaded areas are violin plots with actual data points on top (coloured markers) and median (white coloured marker). Colors for participants are matched to Fig. 4 of the main paper. Pearson’s *r* was computed using Matlab function `corrcoef`.

***Figure S8***

Input and noise are scaled by *dt* = 11/85 in conformity with all other models in this paper. Bias is not scaled by *dt*, as in all other models.

(b) On x-axis we see the values for bias and standard deviation for noise sources. Fig. 6 presents variances, so for comparison standard deviations should be squared.

***Figure S9***

In panel **b**, right, *bias*/*σ* is computed for slow noise model as 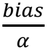, for fast noise model family as 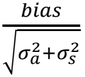, and for model with slow and fast noise (“slow&fast”) as 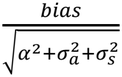.

## Data and code availability

All relevant data and code will be made available in public repository.

## Appendix 1: Equivalent formulations of Weber’s law

Weber’s law was originally formulated by Fechner (original German text, Fechner, Gustav Theodor: Elemente der Psychophysik. Leipzig: Breitkopf und Härtel, 1860, p. 49):

*“Unter relativem Reizunterschiede wird überhaupt der Unterschied der Reize im Verhältnisse zur Summe, oder zum Mittel, oder zum einen der Reize verstanden, was hier gleichgültig ist, sofern mit der Constanz des einen Verhältnisses die Constanz des anderen von selbst gegeben ist. Nicht minder hängt das Gleichbleiben des relativen Reizunterschiedes und des Reizverhältnisses stets solidarisch zusammen, so dass es auch gleichgültig ist, ob man sich auf die Constanz des einen oder anderen bezieht [*…*] Des Näheren nun wird sich durch die folgenden Untersuchungen in verschiedenen Sinnesgebieten heraussteilen, dass, wenigstens innerhalb gewisser Gränzen, ein Unterschied zwischen gegebenen Reizen immer gleich merklich für die Empfindung bleibt, wenn er in demselben Verhältnisse als seine Componenten zu- oder abnimmt, mithin, wenn der relative Reizunterschied und, was damit zusammenhängt, wenn das Verhältniss der Reize sich gleich bleibt, wie sich auch die absolute Grösse des Reizunterschiedes und der Reize ändere*.*”*

Our English translation of the above paragraph is as follows (numbers in brackets are ours):

“*By relative stimulus difference is generally understood [1] the difference of the stimuli in relation to the sum, or [2] to the mean, or [3] to one of the stimuli, which is indifferent here, provided that with the constancy of the one relation the constancy of the other is given by itself. In the same way, the constancy of the relative difference of the stimuli and of [4] the ratio of the stimuli is always connected in solidarity, so that it is also indifferent whether one refers to the constancy of one or the other […] The following investigations in different sensory areas will show that, at least within certain limits, a difference between given stimuli always remains the same for the sensation if it increases or decreases in the same proportion as its components, i*.*e. if the relative stimulus difference and, being connected with it in solidarity, if the ratio of the stimuli remains the same, while the absolute magnitude of the stimulus difference and the stimuli change*.*”*

Given stimulus intensities *S*_1_ and *S*_2_, Weber’s law thus states that perception is invariant to changes in physical stimuli *S*_1_ and *S*_2_ as long as one of the four following relative quantities is fixed (each refers to a number in brackets in the cited text above):

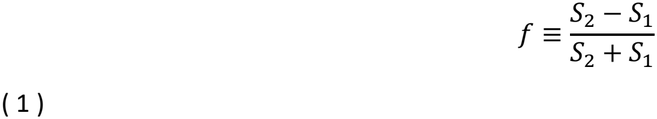

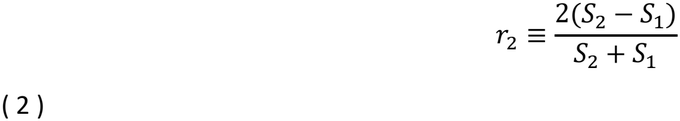

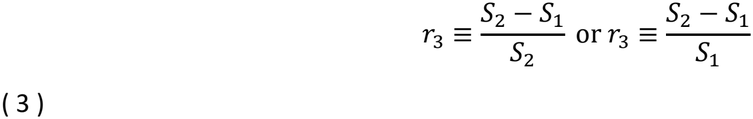

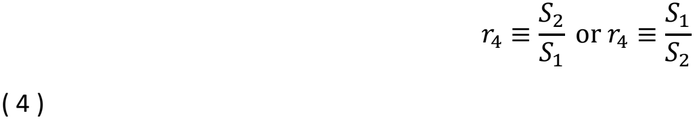

If one of these quantities is fixed, then all are. Thus, all the above formulations of Weber’s law are equivalent, and the choice between them depends purely on convenience given the experiment design.

## Appendix 2: Separable effects of two axes of difficulty

A key feature of our task is that is involves two “axes” along which task difficulty can be controlled, i.e. motion strength and sequence difficulty (Fig. 1b). Interestingly, we find that these two axes have *separable* influences on task performance—performance depends on the weighed relative evidence *k* · *S*_*rel*_ (Fig. 2g-i), which is obtained as a product of two factors that separately capture difficulty due to each individual axis. What is the origin of their separable influence? In particular, why does the motion strength *k* not operate on both the numerator and denominator in the computation of relative evidence: 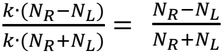, in which case it would cancel out?

The answer lies in the fact that Weber’s law affects even the perception of a single pulse, which itself reflects the comparison of two quantities, i.e. the relative motion energy towards right and left. Here the two relevant quantities are presented simultaneously, while Weber’s law is more commonly applied to the comparison of two signals presented separately.

As described above, each pulse is constructed as a sum of two filters corresponding to opposing directions of motion, as: 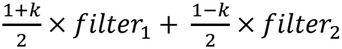, where *filter*_1_ is the dominant signal (rightward or leftward motion), multiplied by a higher weight 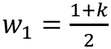 is the competing signal (motion in the direction opposite to the first one, with the same speed), multiplied by a lower weight 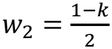. A “rightward” pulse would thus have magnitude *w*_1_ for the rightward signal and a lower magnitude *w*_2_ for the leftward signal (and vice versa for a “leftward” pulse).

The dependency of performance on weighted relative evidence then follows from the assumption that the decision is ultimately based on a comparison of the total rightward and leftward signals in the sequence, and that this comparison does itself follow Weber’s law. The total amount of rightward signal observed after *N*_*R*_ rightward pulses and *N*_*L*_ leftward pulses is *w*_1_ · *N*_*R*_ + *w*_2_ · *N*_*L*_, and the total amount of leftward signals observed at the same time is *w*_2_ · *N*_*R*_ + *w*_1_ · *N*_*L*_. If the comparison between the two follows Weber’s law, then performance will depend on the corresponding relative evidence, namely:

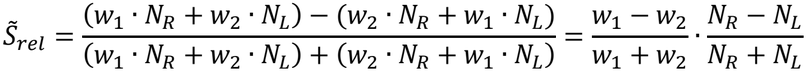

Notice that if we substitute the definitions or *w*_1_ and *w*_2_ above

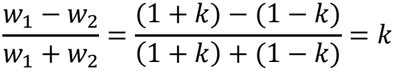

While by definition in Fig.1

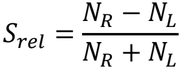

Thus, what we call “weighted relative evidence” (Fig.2) is simply relative evidence if what is being compared towards a decision are the total magnitudes of the rightward and leftward motion signals shown in a sequence:

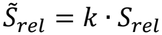

Notably, task variables analogous to our motion strength *k* are often employed to control the difficulty of decision, for example as the motion coherency in the random-dots discrimination task (*33, 64, 65, 67, 113*–*115, 121*), as odor mixture in olfactory decisions (*70, 71, 73, 74*), visual contrast (*75*), general knowledge (*72*), or auditory clicks (*70, 72, 120*). Such task-variables are typically expressed as a fraction of two quantities (i.e. as relative evidence) and used directly in models incorporating only fast noise. Such an approach may mean that Weber’s law is “baked into” the decision process, but without an underlying mechanistic explanation like slow noise.

